# The Dyrk2 kinase is required for axonal regeneration after spinal cord injury in lampreys and zebrafish

**DOI:** 10.64898/2026.11.26.769495

**Authors:** Laura González-Llera, Ana Salgueiro-Lago, Gabriel N. Santos-Durán, Daniel Sobrido-Cameán, Ismael Hernández-Núñez, Álvaro J. Arana, Ana Quelle-Regaldie, Carmen Núñez-González, Diego Robledo, Juan Pérez-Fernández, Daniel Romaus-Sanjurjo, Laura Sánchez, Antón Barreiro-Iglesias

## Abstract

Failure of axonal regeneration after spinal cord injury (SCI) underlies functional deficits in mammals, whereas regenerating vertebrates such as lampreys and zebrafish spontaneously restore descending axonal connections. Identifying conserved intrinsic regulators of this regenerative competence is essential for developing pro-repair strategies. We previously showed that activation of GABAB receptors with baclofen enhances axon regeneration in lamprey descending neurons. Transcriptomic profiling of baclofen-treated brainstems revealed *dyrk2*, encoding the Dual-specificity tyrosine phosphorylation-regulated kinase 2 (Dyrk2), as one of the most significantly upregulated genes. Here, we demonstrate that Dyrk2 is a conserved and neuron-intrinsic driver of spontaneous axonal regeneration after complete SCI in fishes. Quantitative PCR confirmed baclofen-induced upregulation of *dyrk2* in the injured lamprey brainstem. Immunofluorescence revealed Dyrk2 protein expression in identifiable descending neurons in both control and injured lampreys. Pharmacological inhibition of Dyrk2 with LDN-192960 after complete SCI significantly reduced axonal regeneration of individually identifiable giant and cholecystokinergic descending neurons at 10 weeks post-lesion, without impairing gross locomotor performance. Targeted knockdown using a translation-blocking morpholino applied at the lesion site decreased Dyrk2 protein levels in lamprey descending neurons and recapitulated the regenerative deficit, demonstrating a cell-autonomous requirement. To test evolutionary conservation, we performed complete SCI in larval zebrafish. Dyrk2 inhibition markedly reduced axonal bridge formation, whereas selective Dyrk1A/1B inhibitors had no effect, supporting pathway specificity. CRISPR/Cas9-mediated disruption of *dyrk2* generated high-efficiency crispants that exhibited impaired axonal bridging without overt developmental abnormalities. Together, pharmacological and genetic evidence across two phylogenetically distant vertebrates establishes Dyrk2 as a conserved regulator of spontaneous axonal regeneration.

## 1. Introduction

Spinal cord injury (SCI) is a devastating condition that causes long-lasting neurological impairment, largely because injured axons in the mammalian central nervous system show little regenerative capacity (see Zheng and Tuszynski, 2023; Tomé and Almeida, 2024). The failure of axonal regrowth severely limits circuit reconstruction and functional recovery, highlighting the need to identify molecular pathways that can be targeted to promote repair. In contrast to mammals, regenerating vertebrates such as lampreys and zebrafish can spontaneously re-establish descending axonal connections after complete SCI, providing powerful experimental models for uncovering conserved pro-regenerative mechanisms (Rodicio and Barreiro-Iglesias, 2012; Cigliola et al., 2020, El-Daher and Becker, 2020; Sobrido-Cameán and Barreiro-Iglesias, 2022; Tsata and Wehner, 2021; Tendolkar and Mokalled, 2025).

Growing evidence indicates that successful axonal regeneration depends not only on a permissive extracellular environment but also on intrinsic neuronal programs activated after SCI. In the sea lamprey, we previously demonstrated that activation of GABAB receptors expressed in descending neurons by endogenous GABA promotes spontaneous axonal regeneration of identifiable descending neurons after complete SCI (Romaus-Sanjurjo et al., 2018, 2019). Moreover, pharmacological activation of GABAB receptors with the selective agonist baclofen further enhanced axonal regeneration of descending neurons after SCI in lampreys (Romaus-Sanjurjo et al., 2018). Interestingly, recent work revealed that baclofen treatment promotes neurological recovery in a preclinical murine model of compression SCI (De Sousa et al., 2022a, 2022b, 2023, 2025) and that early baclofen administration correlates with improved neurological recovery in human SCI patients (Cragg et al., 2019).

Transcriptomic profiling of baclofen-treated lamprey brainstems identified *dyrk2*, which encodes dual-specificity tyrosine phosphorylation-regulated kinase 2 (Dyrk2), among the most significantly upregulated genes, pointing to this kinase as a potential mediator of regenerative competence (Sobrido-Cameán et al., 2020a; see below).

DYRK2 has been implicated in the control of multiple cellular processes relevant to tissue injury and repair, including stress signalling, protein homeostasis, cell survival and cytoskeletal regulation (see Yoshida, 2008; Slepak et al., 2012; Yoshida and Yoshida, 2019; Correa-Sáez et al., 2020; Moreno et al., 2021; see Santos-Durán and Barreiro-Iglesias, 2022). However, its role in axonal regeneration has not been addressed. In the present study, we examined the function of Dyrk2 during spontaneous axonal regeneration after complete SCI using complementary pharmacological and genetic loss-of-function approaches in lampreys and zebrafish. Our findings identify Dyrk2 as a conserved regulator of spontaneous axonal regeneration in the injured vertebrate central nervous system and support the idea that molecular programs activated in naturally regenerative species may reveal candidate therapeutic targets for SCI repair.

## 2. Materials and Methods

### 2.1. Animals

Experiments with animals were performed in accordance with European Union and Spanish guidelines (Directive 2010/63/UE and RD 53/2013) on animal care and experimentation. All animal experimental procedures were approved by the Committee of Bioethics at the University of Santiago de Compostela and the Xunta de Galicia government (Galicia, Spain; lamprey experiments license number: 15012/2020/011; zebrafish experiments license number: 01/20/LU-003).

Mature larval sea lampreys, *Petromyzon marinus* L. (more than 100 mm in body length, 5 to 7 years of age), were collected from the river Ulla with permission from the Xunta de Galicia (license number: AUPES 10/2021) and kept in aerated freshwater aquaria at 14°C and fed with baker’s yeast in the fish facilities of the Faculty of Biology of the University of Santiago de Compostela (code of the facility: ES150780263301) until they were used for the experimental procedures. Lamprey larvae were randomly assigned to the different experimental groups. Animals were deeply anaesthetized with 0.1% tricaine methanesulfonate (MS-222; Sigma) in lamprey Ringer solution (137 mM NaCl, 2.9 mM KCl, 2.1 mM CaCl2, 2 mM HEPES; pH 7.4) before experiments and euthanised by decapitation at the end of the experiments.

Wild-type zebrafish, *Danio rerio*, were kept and raised under standard conditions (Westerfield, 2000) in the zebrafish facilities of the Faculty of Veterinary of the University of Santiago de Compostela (code of the facility: ES270280346401). For experimental analyses, we used zebrafish larvae between 0 and 5 days post-fertilization (dpf). Embryos were collected from the breeding tanks and were divided into Petri dishes with 30 mL of fish water (reverse-osmosis-purified water) at a density of 80 to 100 embryos per dish and were maintained at 28.5°C until they were used for experimental procedures. Zebrafish embryos/larvae were randomly assigned to the different experimental groups. Zebrafish larvae were deeply anaesthetized with 0.02% MS-222 (Sigma) in reverse-osmosis-purified water before experiments and euthanised by MS-222 overdose at the end of the experiments.

The specific number of animals used for each experiment is indicated below or in the figures.

### 2.2. Complete spinal cord injury in larval sea lampreys

SCI surgeries in larval sea lampreys were performed as described (Barreiro-Iglesias et al., 2014). The spinal cord was exposed dorsally at the level of the 5^th^ gill opening by making a longitudinal incision with a #11 scalpel. A complete spinal cord transection was performed with Spring scissors (15024-10, Fine Science Tools). Completeness of the SCI transection was confirmed under the microscope by visualizing the spinal cord cut ends after surgery and was confirmed 24 h later by checking that there were no caudally propagating movements below the site of injury. After surgery, larvae were allowed to recover in individual tanks (with 200 mL of freshwater) at 19.5°C for 1 week, 9 days, 4 weeks or 10 weeks.

### 2.3. qPCR experiments after a baclofen treatment in injured lampreys

For qPCR analysis of *dyrk2* expression (Ensembl gene: ENSPMAG00000001182; Ensembl transcript: ENSPMAT00000001314.1; GenBank transcript: XM_032954158.1), five samples (each pooling eight lamprey brainstems) were collected from each experimental group at 9 days post-lesion (dpl): vehicle (DMSO)-treated controls and baclofen-treated animals (PHR1682, Sigma; CAS: 1134-47-0). Baclofen treatments were performed as previously described (Romaus-Sanjurjo et al., 2018).

The brainstems of control and baclofen-treated larvae were dissected out and immediately put in RNAlater (Ambion Inc.). RNA extraction was performed using the RNeasy mini kit (Qiagen) with DNase treatment following the manufacturer’s instructions. Isolated RNAs were eluted in nuclease-free water. RNA quality and quantity were evaluated in a Bioanalyzer (Bonsai Technologies) and in a NanoDrop ND-1000 spectrophotometer (NanoDrop Technologies Inc.). RNA samples were stored at -80°C until use for qPCR.

Specific primers for targeted genes were designed using Primer3: *dyrk2*-forward: CGCTTAGACGCCGGTAGGTC, *dyrk2*-reverse: GGGGCGGGCAAAAATATAATGGAA, *gapdh*-forward: CAGATTCGTCCAGCTCCGTT, *gapdh*-reverse: CCATTGTGGAGCGGATGTCA. qPCR was performed on a Stratagene Mx3005P thermocycler (Agilent Technologies) using Brilliant III Ultra-Fast SYBR Green qPCR Master Mix in a final volume of 12.5 µL following the manufacturer’s protocol with 1 µL of cDNA per reaction. Primer concentration was 300 nM and each sample was run in duplicate. The cycling parameters were: 50°C for 2 min, 95°C for 10 min, followed by 40 cycles of amplification at 95°C for 15 s and 60°C for 1 min. After amplification, a dissociation step was performed raising the temperature from 65 to 95°C to create a melting curve and ensure the presence of a single amplification product. qPCR data were acquiered using the MxPro software (Agilent Technologies) and quantification cycle values (Cq) calculated for each replicate and then averaged to obtain the final Cq value. *dyrk2* Cq values were normalized using the reference gene (*gapdh*), and fold changes were calculated for each sample using the average of the controls as reference.

### 2.4. Dyrk2 immunofluorescence on lamprey brain sections

For anti-Dyrk2 immunofluorescence experiments in larval lampreys, the brain was dissected out and fixed by immersion in 4% paraformaldehyde (PFA) in 0.05 M Tris-buffered saline pH 7.4 (TBS) for 6 hours at 4°C. The samples were then rinsed in TBS, cryoprotected with 30% sucrose in TBS, embedded in Neg-50^TM^ (Thermo Scientific), frozen in liquid nitrogen-cooled isopentane, and cut on a cryostat (16 µm thickness) in transverse planes. Sections were mounted on Superfrost® Plus glass slides (Thermo Scientific). Sections were first treated with 0.01 M citrate buffer, pH 6.0, for 30 min at 90°C for heat-induced epitope retrieval, allowed to cool for 10 min at room temperature in distilled water and rinsed in TBS. The sections were first incubated with a rabbit polyclonal anti-Dyrk2 antibody (dilution 1:200; HPA027230, Sigma; RRID:AB_1847925) at room temperature overnight. The sections were then rinsed in TBS and incubated for 1 hour at room temperature with a Cy3-conjugated goat anti-rabbit antibody (dilution 1:500; AP132C, Millipore; RRID: AB_92489). All antibodies were applied in a solution containing 15% normal goat serum and 0.2% Triton as detergent. Sections were finally rinsed in TBS and distilled water and mounted with Mowiol (Sigma). Sections of controls and experimental animals were always processed in parallel in these immunofluorescence experiments. Sections omitting the incubation with the primary antibody yielded no fluorescent labelling (not shown). Experiments with morpholinos blocking the translation of the sea lamprey *dyrk2* mRNA in lamprey descending neurons supported the specificity of primary antibody labelling (see Results section).

### 2.5. Dyrk2 pharmacological inhibition in lampreys after a complete spinal cord injury

Lampreys with a complete SCI were treated with the selective Dyrk2 inhibitor LDN-192960 dihydrochloride (SML0755, Sigma; DC8231, DC Chemicals; CAS: 2309172-48-1; IC_50_ for Dyrk2 of 48 nM). Larval lampreys were treated 3 times per week (at 12.5 µM) for 2 weeks, starting 1 hour after the SCI surgery by adding 200 µL of the LDN-192960 dihydrochloride stock solution (12.5 mM in DMSO) to the 200 mL of water where the animals were left after surgery (the 200 mL of water were also replaced on each day of the pharmacological treatments). Control animals with a complete SCI were treated with 200 µL of DMSO on the same days. Larvae were allowed to recover for 10 weeks post-lesion (wpl), when they were processed for CCK immunofluorescence experiments or for tracer labelling experiments (see below).

### 2.6. Analysis of swimming behaviour in lampreys after a complete spinal cord injury

The assessment of swimming ability was made from 1-minute video recordings (iPhone 13 Pro Max camera at 60 fps, Apple). At 10 wpl, control and LDN-192960 dihydrochloride treated larvae were individually placed in an aquarium (36×23×10.5 cm) and, after 30 min of acclimatisation, swimming activity was initiated by pinching the tail of the larva using a forceps. To extract swimming dynamics from the video recordings, we tracked the animals using DeepLabCut 2.3 (Mathis et al., 2018), a Python software package that performs motion capture based on transfer learning with deep neural networks. The obtained data were analysed using custom written Matlab R2020b scripts. For video analysis, first one label was placed in the head in 40 frames chosen randomly from each video. The network was then trained, and once the training was evaluated, videos were analysed to extract the trajectories of the label.

To calculate swimming distance, the position of the head in the X and Y axes was extracted during a continuous swimming event of 1 min, and the distance travelled between adjacent frames was calculated using the arc length formula. Total distance in the 1-minute swimming event was calculated by summing the individual arc distances. The length of the swimming chamber was compared to its video image in pixels to provide a reliable conversion index so that the distance travelled could be translated into centimetres.

### 2.7. Cholecystokinin immunofluorescence in lamprey spinal cord sections

The spinal cord region between the 5^th^ and 6^th^ gill openings of control and LDN-192960 dihydrochloride-treated 10 wpl animals was dissected out and fixed in 4% PFA. The spinal cord samples were then rinsed in TBS, cryoprotected with 30% sucrose in TBS, embedded in Neg-50^TM^ (Thermo Scientific), frozen in liquid nitrogen-cooled isopentane, and cut serially on a cryostat (18 µm thickness) in transverse planes. Sections were mounted on Superfrost® Plus glass slides (Thermo Scientific). The sections were first incubated with a purified rabbit polyclonal anti-sea lamprey CCK-8 antibody (dilution 1:200; generated by Biomedal; see Sobrido-Cameán et al., 2020b) at room temperature overnight. The sections were then rinsed in TBS and incubated for 1 hour at room temperature with a Cy3-conjugated goat anti-rabbit antibody (1:500; AP132C, Millipore; RRID: AB_92489). All antibodies were applied in a solution containing 15% normal goat serum and 0.2% Triton as detergent. Sections were finally rinsed in TBS and distilled water and mounted with Mowiol (Sigma). Controls of the specificity of the primary antibody were previously reported (Sobrido-Cameán et al., 2020b).

### 2.8. Dyrk2 morpholino treatments after a complete spinal cord injury in lampreys

Lampreys with a complete SCI were treated with a translation-blocking Dyrk2 morpholino. The spinal cords were transected at the level of the 5^th^ gill (as indicated above), and 1 µl of the morpholino solutions (1 mM in Milli-Q water) were applied on the rostral stump of the transected spinal cords. The morpholinos were designed by GeneTools and included an active translation-blocking Dyrk2 morpholino (5′-GAACAGCAGGCAGCCTTGCATTTG-3′) generated against the translation initiation region of the sea lamprey *dyrk2* mRNA sequence (Suppl. Fig. 2a) and the GeneTools standard control non-targeting morpholino (5′-CCTCTTACCTCAGTTACAATTTATA-3′). During recovery from the SCI, the morpholinos are retrogradely transported to the cell soma of lamprey descending neurons where they can knock down the expression of the target mRNA (Zhang et al., 2015; Fogerson et al., 2016; Chen et al., 2017; Hu et al., 2017; Romaus-Sanjurjo et al., 2018; Sobrido-Cameán et al., 2019; Sobrido-Cameán and Barreiro-Iglesias, 2022). The GeneTools standard control morpholino has been used in different studies performing morpholino treatments after SCI in larval lampreys (Zhang et al., 2015; Hu et al., 2017; Sobrido-Cameán et al., 2019). Control injured animals treated with the control morpholino, and injured animals treated with the translation-blocking Dyrk2 morpholino were always processed in parallel. Animals were allowed to recover for 4 or 10 wpl. 4 wpl animals were processed for Dyrk2 immunofluorescence experiments (see above) and 10 wpl animals were processed for tracer labelling experiments (see below).

### 2.9. Tracer labelling of regenerated identifiable neurons in larval lampreys

Axon regeneration was assessed in 10 wpl control (DMSO or control morpholino) and treated (LDN-192960 dihydrochloride or Dyrk2 morpholino) animals using Neurobiotin (Vector) as a retrograde tracer as previously described (Sobrido-Cameán et al., 2019). Briefly, at 10 wpl a second complete spinal cord transection was performed 5 mm below the site of the original transection and Neurobiotin (Vector) was applied to the rostral end of the transected spinal cord with the aid of a minute pin (#000). Animals were allowed to recover for 1 week to allow transport of the neuronal tracer from the application point to the soma of descending identifiable neurons. Since the original SCI is a complete spinal cord transection, only neurons whose axons regenerate at least 5 mm below the site of injury are labelled by the tracer. The presence of Neurobiotin in whole-mounted brains was detected using Avidin-D-FITC conjugated (dilution 1:500; Vector) after 4% PFA fixation for 6 hours at RT.

### 2.10. Generation of zebrafish *dyrk2* crispants

#### 2.10.1. sgRNA design and in vitro transcription

Three single guide-RNAs (sgRNAs) targeting exon 3 of the *dyrk2* gene (ZDB-GENE-030131-2804) were designed using CRISPRscan (https://www.crisprscan.org). These guides were selected based on high predicted on-target efficiency, favourable GC content and PAM sequence, low off-target risk, and proximity to functionally relevant coding regions. Exon 3 is the last coding exon shared by all *dyrk2* isoforms, making it an ideal site for generating null alleles. The final selected guides (named sgRNA1, sgRNA2, and sgRNA3) and their corresponding oligonucleotide sequences are listed in Supplementary Table 1.

For each guide, a gene-specific forward primer containing a T7 promoter sequence and a universal reverse primer encoding the tracrRNA overlap were used to amplify a 117 bp DNA template via PCR. The 5′ modifications in the sgRNA template sequences were introduced to facilitate T7 transcription. In vitro transcription was performed using the T7 Maxiscript Kit (Thermo Fisher) according to the manufacturer’s instructions. Reactions were incubated overnight at 37°C, treated with DNase, and precipitated with LiCl and cold ethanol. RNA pellets were resuspended in DEPC-treated Milli-Q water, and RNA integrity was verified by gel electrophoresis. Final concentrations were adjusted to 240 ng/μL using a Nanodrop spectrophotometer. All guide and primer sequences are listed in Supplementary Table 1.

#### 2.10.2. CRISPR/Cas9 microinjection in zebrafish

Ribonucleoprotein (RNP) complexes were prepared by incubating sgRNAs (15-40 ng/μL total final sgRNA concentration) with Cas9 protein (TrueCut v2, Invitrogen; 300 ng/μL) in 0.2 M KCl and 0.05% phenol red. The mixture was incubated for 10 minutes at room temperature and kept on ice before injection. Zebrafish embryos at the one-cell stage were injected with 1-2 nL of the RNP solution using a PC-10 pneumatic injector (Narishige) and borosilicate capillary needles (1.0 mm OD × 0.75 mm ID). Injected embryos were maintained in reverse osmosis-purified water at 28.5°C until they were used for genotyping or for the SCI experiments (see below).

To control for stress related effects, potential off-target effects or non-specific editing caused by Cas9 activity alone, some embryos were injected with Cas9 protein and a non-targeting sgRNA against green fluorescent protein (GFP). This sgRNA does not recognize any zebrafish genomic site and served as a negative control. The sequence of this guide was obtained from the study by Tsarouchas et al., 2018 (Suppl. Table 1), where it was also used as a control in CRISPR experiments in zebrafish with a SCI.

#### 2.10.3. DNA extraction, PCR and genotyping analysis in zebrafish

At 72 hours post-fertilization (hpf), *dyrk2* crispant embryos (injected with Cas9 and the 3 sgRNAs or with Cas9 and just sgRNAs 1 and 3) or control embryos (injected with Cas9 and the GFP sgRNA) were collected. Validation of sgRNA1/sgRNA3 co-injection included three injection groups. Eight injected embryos and eight control embryos were collected from each injection group and analysed individually. Genomic DNA was extracted by boiling embryos in 120 μL of 10% Chelex-100 (Bio-Rad) at 100°C for 15 minutes, followed by Proteinase K treatment (3.1 μL of a 20 mg/mL stock per 120 μL of lysate; Roche CustomBiotech) at 56 °C for 1 hour and inactivation at 100°C for 15 minutes. Three primer pairs were designed using NCBI Primer-BLAST to amplify different regions of the *dyrk2* locus (Suppl. Table 2): one external pair (EF/ER) spanning all sgRNA sites, and two internal pairs (1F/1R and 2F/2R) targeting smaller regions to improve Sanger sequencing quality. Primers were validated based on melting temperature (∼60 °C), amplicon size, and absence of secondary structures. PCR was performed using AmpliTaq Gold DNA Polymerase (Applied Biosystems), and products were verified on 1% agarose gels prepared in TAE with 1.7 μL of SYBR Safe (10,000X; Invitrogen) per 35 mL.

To preliminarily assess editing efficiency and detect mosaic indel events in F0 embryos (crispants), PCR products were first analysed by heteroduplex mobility assays on native polyacrylamide gels. Gels were prepared from a 30% acrylamide/bisacrylamide 29:1 stock solution (Bio-Rad) with Tris-Borate-EDTA 5X (TBE, Invitrogen), distilled water, 10% ammonium persulfate (Bio-Rad), and TEMED (Bio-Rad). DNA samples were prepared by mixing 1 μL of loading buffer and 8 μL of PCR product and loaded onto the gels. Electrophoresis was performed in vertical Mini-PROTEAN Tetra systems (Bio-Rad) using 1X TBE running buffer at 140 V. Gels were stained with SYBR Safe DNA Gel Stain (10,000X; Invitrogen) diluted 1:25 in distilled water for 20 minutes in darkness with agitation. The presence of heteroduplex bands, visualized as additional slower-migrating bands or altered mobility profiles, was interpreted as evidence of CRISPR-induced insertions or deletions in individual embryos. Samples showing heteroduplex patterns were selected for subsequent Sanger sequencing analysis.

PCR products were treated with ExoSAP-IT Express PCR Product Cleanup Reagent (Applied Biosystems, Thermo Fisher Scientific), following the manufacturer’s protocol, and subsequently subjected to Sanger sequencing using the BigDye Terminator v3.1 Cycle Sequencing Kit (Applied Biosystems, Thermo Fisher Scientific). Sequencing reactions were run on an ABI 3730xl DNA Analyzer (Applied Biosystems). Chromatograms (.ab1 files) were analysed using Benchling (Benchling) for sequence alignment, and indel frequencies were quantified using the ICE (Inference of CRISPR Edits) analysis tool (Synthego).

#### 2.10.4. Data visualization and analysis in CRISPR experiments in zebrafish

GraphPad Prism 9 was used to plot individual ICE editing-efficiency values and the percentage of embryos with editing detected by ICE in each injection group. Edited allele visualization and sequence alignment were performed using R (v4.3.1) with a custom script. The script imported .json files generated by ICE, extracted the edited sequences and their relative frequencies, and produced a colour-coded alignment plot. The analysis used the packages jsonlite, tidyverse, ggplot2, and stringr. Individual bases were represented using a specific colour palette: adenine (green), thymine (red), guanine (orange), cytosine (blue), deletions (gray), and cut site delimiters (black). This visualization allowed for clear comparison of editing outcomes and their relative abundance within each sample.

### 2.11. Gross morphological analysis of control vs *dyrk2* crispant larvae

Control (injected with Cas9 and the GFP sgRNA) and *dyrk2* crispant (injected with Cas9 and both sgRNA1 and sgRNA3) 4 dpf larvae were euthanised by MS-222 (Sigma) overdose and fixed by immersion in 4% PFA for 1 h. Samples were then rinsed in PBS and mounted with 70% glycerol in PBS.

### 2.12. Complete spinal cord injury in larval zebrafish

Complete spinal cord transections in wild-type or crispant 3 dpf zebrafish larvae were performed as previously described (Ohnmacht et al., 2016; González-Llera et al., 2024a). Briefly, 3 dpf zebrafish were anaesthetized in E3 medium containing 0.02% MS-222 (Sigma). Larvae were transferred to a Petri dish with a roughened surface. Following removal of excess water, the larvae were placed in a lateral position, and the tip of a sharp 30 G × 1/2″ hypodermic needle was used to transect the dorsal part of the trunk at the level of the urogenital pore. Care was taken to avoid injuring the notochord. After the complete transection SCI, larvae were returned to E3 medium. Injured animals were checked 1 h after surgery to confirm that they were correctly injured (i.e. they had a full transection SCI but did not have bulging tissue coming from an injured notochord). Injured larvae were allowed to recover for 2 days in 24-well plates (in groups of 5 larvae per well with 2 mL of E3 medium) after the SCI. Control injured (DMSO-treated or crispant controls) animals were always processed in parallel to treated (drugs or *dyrk2* crispants) injured animals.

### 2.13. Drug treatments in zebrafish with a complete SCI

Drugs [the Dyrk2 inhibitor LDN-192960 dihydrochloride (see above) and the Dyrk1A/B inhibitors AZ191 (HY-12277, MedChemExpress; CAS: 1594092-37-1; IC_50_ of 17 nM for Dyrk1B) and INDY (SML1011, Sigma; CAS: 1169755-45-6; IC_50_ of 240 nM for Dyrk1A and of 230 nM for DYRK1B)] were diluted in DMSO at stock concentrations of 10 mM. For treatments, 2 or 1 μL of the stock solutions were diluted in 2 mL of E3 medium (working dilutions of 10 or 5 μM). Injured wild-type larvae were treated right after injury in groups of 5 animals per well in 24-well plates for 2 days until they were 5 dpf. Control injured animals were treated with DMSO alone.

### 2.14. Analysis of swimming behaviour in zebrafish after a complete spinal cord injury

For swimming analyses, 5 dpf larvae were transferred to 24-well plates (1 animal per well). Before measuring locomotor activity, larvae were left in E3 medium without LDN-192960 or DMSO (control group) for 1 h. Larvae were acclimated for 3 min in darkness inside the Zebrabox (Viewpoint Life Sciences) before testing. Locomotor activity was assessed during three cycles of alternating light and dark phases. The Zebralab (Viewpoint Life Sciences) quantization setting was 5 min per phase (30 min in total), whereas the recorded phases lasted approximately 6 min each (approximately 36 min in total). Tracking data were obtained using Zebralab, which provided the parameter of total swimming distance. The scale factors provided by the system were x scale = 0.00993485, y scale = 0.00993485, and scale unit = mm, allowing for the spatial data to be expressed in centimetres.

### 2.15. Whole-mount anti-acetylated alpha-tubulin immunofluorescence in zebrafish larvae

Control and treated (*dyrk2* crispants or drug-treated) 5 dpf larvae were euthanised by MS-222 (Sigma) overdose and then fixed with 4% PFA for 1 h at 4°C. After washing in PBS with 0.1% Tween, larvae were processed for tissue permeabilization as previously described (John et al., 2022). Then, larvae were incubated with a mouse monoclonal anti-acetylated alpha-tubulin antibody (1:300; T6793, Sigma; RRID: AB_477585) for 3 nights at 4°C. Then, they were rinsed in PBST and incubated for 2 nights at 4°C with an FITC-conjugated goat anti-mouse antibody (1:200; F2761, Invitrogen; RRID: AB_2536524). Antibodies were diluted in PBS with 1% Triton X-100 and 4% bovine serum albumin. Larvae were mounted with 70% glycerol in PBS. Control and treated larvae were always processed in parallel, and the same antibody solutions were used for both control and treated animals in each experiment. Controls omitting the primary antibody led to no staining at all.

### 2.16. Confocal photomicrographs and analyses of histological data

A Stellaris 8 confocal microscope (Leica) was used to acquire images of the lamprey brain and spinal cord sections processed for Dyrk2 or CCK immunofluorescence, of whole-mounted lamprey brains labelled with Neurobiotin or of whole-mounted larval zebrafish labelled with acetylated alpha-tubulin immunofluorescence. For quantifications, the images of control and treated animals were taken with the same confocal settings.

Dyrk2 immunofluorescence intensity (mean gray value) was measured in transverse sections of M1, M2, and M3 neurons of the lamprey diencephalon/mesencephalon. For each neuron, the mean fluorescence intensity [arbitrary units (A.U.)] was calculated by averaging the values obtained from its individual transverse sections using the Fiji software (ImageJ; Schindelin et al., 2012). Subsequently, a mean fluorescence intensity value was calculated for each animal by averaging the values obtained from its individually identified neurons.

Regenerated CCK-ir axonal profiles were quantified in photomicrographs of transverse sections of the lamprey spinal cord using the FeatureJ plugin of the Fiji software (Fernández-López et al., 2014; González-Llera et al., 2022, 2024b). A threshold was determined to obtain the most accurate images when converting them to binary black and white images for profile quantification. We quantified the number of CCK-ir axonal profiles in one out of every four consecutive spinal cord sections starting at the level of the 6^th^ gill opening and moving rostrally. Nine sections were analysed per animal covering 648 µm of spinal cord below the site of injury. The mean number of CCK-ir axonal profiles per section was obtained for each animal based on the quantification of the 9 sections (each data point in the graphs represents one larva).

The quantification of Neurobiotin-labelled (regenerated) giant identifiable neurons in lamprey brain whole-mounts was performed on the confocal images or under the Leica fluorescence microscope. For each experiment, we calculated the percentage of regenerated identifiable neurons per animal (each dot in the graphs represents one larva), and the total number of regenerated and non-regenerated neurons for each experimental group (control and treated).

As an indicator for axon regeneration in zebrafish larvae, we determined the extent of continuous labelling of axons across the SCI site in whole-mount preparations, termed axonal bridging. We determined the dorsoventral axonal bridge thickness and the cross-sectional area of the bridge at its narrowest point in the confocal photomicrographs by using LAS X Office software (Leica). Each dot in the graphs represents one larva.

Photomicrographs of zebrafish larvae for morphological analyses were taken with an Olympus BX51 microscope equipped with a digital camera (Olympus DP70) and using a 4x objective. Eye diameter and body length of each larva were measured using the Fiji software (Schindelin et al., 2012).

### 2.17. Statistical analyses

Each experiment with locomotor analyses or cell/fluorescence quantifications was carried out in a minimum of 3 different clutches of animals (biological replicates) for each different drug treatment, and a minimum of 10 animals were included in each experimental group. n numbers for each experimental group are indicated above or in the figures. Statistical analyses were performed with Prism 9 (GraphPad software, La Jolla, CA, USA). Normality of the data was determined with the D’Agostino-Pearson test. To determine statistically significant differences (p < 0.05) between two groups of normally distributed data, we used an unpaired (Student’s) t-test (two-tailed). To determine statistically significant differences between two groups of non-normally distributed data, we used a Mann-Whitney U test (two-tailed). A Fisher’s exact test was used to determine significant di erences when comparing the total number of regenerated and non-regenerated identifiable neurons in lamprey experiments. Data are provided as mean ± SEM. Exact p-values are given in the figures.

## 3. Results

### 3.1. A baclofen treatment increases *dyrk2* expression in the brainstem of injured lampreys

In previous work, we showed that a baclofen treatment promotes axonal regeneration following complete SCI in lampreys (Romaus-Sanjurjo et al., 2018). In a subsequent study, we performed an RNA-seq analysis of the brainstem, which contains the descending neurons, of larval sea lampreys treated with baclofen after complete SCI (Sobrido-Cameán et al., 2020a). This transcriptomic analysis identified 82 differentially expressed genes at 9 dpl, including 64 upregulated and 18 downregulated genes, in baclofen-treated animals compared to vehicle-treated controls (Sobrido-Cameán et al., 2020a). Among the most significantly upregulated transcripts was *dyrk2*, which ranked within the top ten upregulated genes (logFC = 0.64, p = 6.35 x 10 ; Fig. 1a,b; Sobrido-Cameán et al., 2020a).

**Figure 1.**
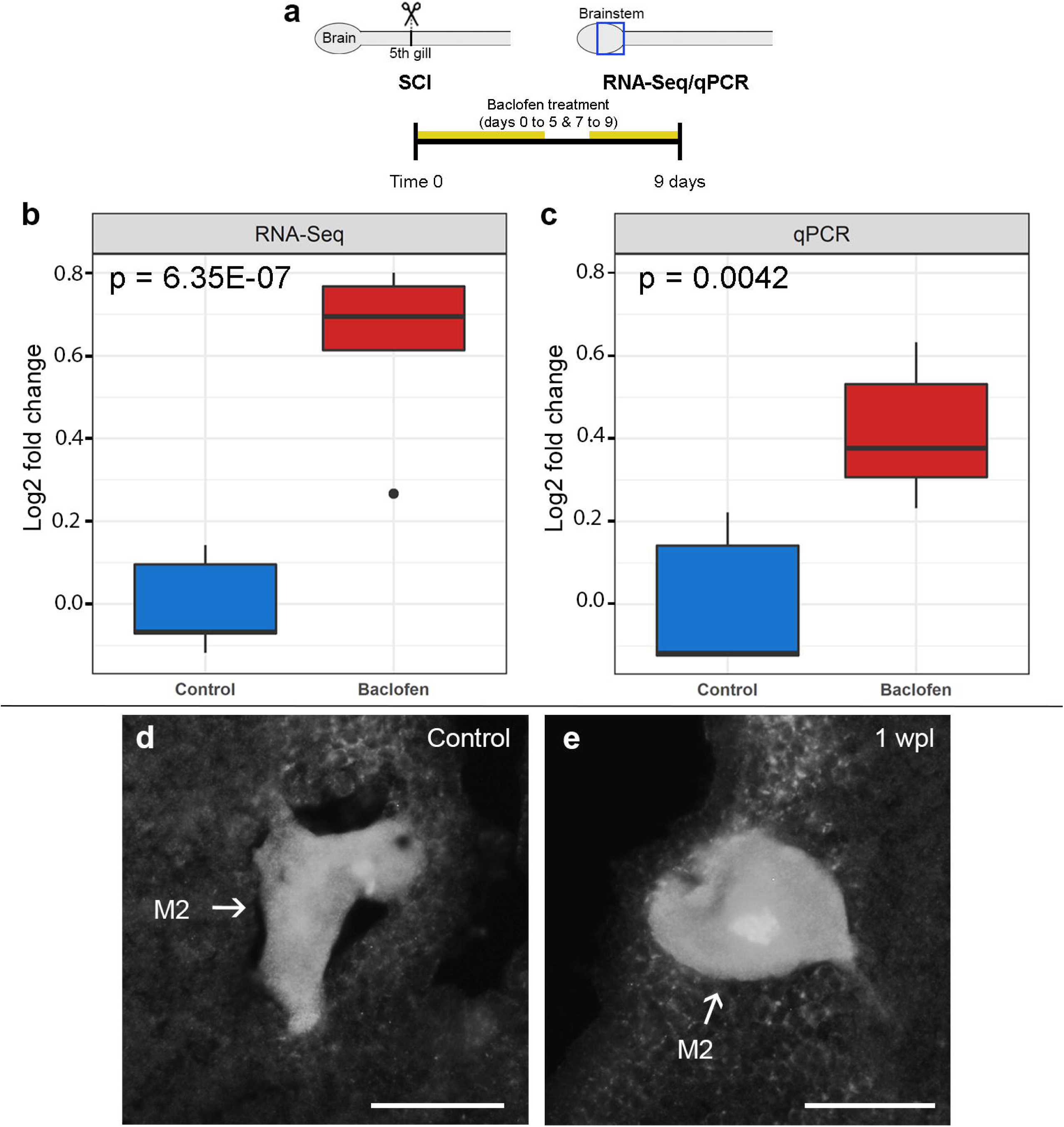
Baclofen treatment increases *dyrk2* expression in the brainstem of spinal cord-injured larval sea lampreys, and Dyrk2 protein is expressed in identifiable descending neurons. (a) Schematic representation of the experimental protocol. Larval sea lampreys underwent a complete spinal cord injury (SCI) at the level of the fifth gill and were treated with baclofen from days 0 to 5 and 7 to 9 post-lesion. Brainstems were collected at 9 dpl for RNA-seq and qPCR analyses. (b) RNA-seq analysis showing significantly increased *dyrk2* mRNA expression in the brainstem of baclofen-treated animals compared with vehicle-treated controls (logFC = 0.64, p = 6.35 x 10 ; data from Sobrido-Cameán et al., 2020a). (c) qPCR analysis confirming the significant upregulation of *dyrk2* expression following baclofen treatment (logFC = 0.41, p = 0.0042; n = 5 biological samples per experimental group, each containing 8 pooled brainstems). (d, e) Representative confocal photomicrographs of transverse brain sections showing Dyrk2 immunoreactivity in the soma of the identifiable M2 descending neuron (arrows) in an uninjured control larva (d) and a larva at 1 wpl (e). Scale bars: d, e: 50 µm.

To validate our previous RNA-seq findings, we now performed qPCR, which confirmed a significant upregulation of *dyrk2* mRNA expression in the brainstem of baclofen-treated larvae at 9 dpl compared to vehicle-treated controls (logFC = 0.41, p = 0.0042; Fig. 1a,c). These results indicate that baclofen treatment, which enhances axonal regeneration, increases *dyrk2* expression in the injured larval sea lamprey brainstem.

For both RNA-seq and qPCR analyses, total RNA was extracted from the entire brainstem, a heterogeneous brain region comprising descending and non-descending neurons as well as glial cells. To determine whether the Dyrk2 protein is expressed specifically in identifiable descending neurons, we performed immunofluorescence labelling. We focused on the M1, M2 and M3 descending neurons, which can be reliably identified in transverse brain sections. Anti-DYRK2 immunofluorescence revealed strong Dyrk2 immunoreactivity in the soma of M1, M2, and M3 neurons in both uninjured control animals and animals at 1 wpl (Fig. 1d,e).

Together, transcriptomic and immunofluorescence data demonstrate that baclofen treatment increases *dyrk2* mRNA expression in the brainstem at 9 dpl and that Dyrk2 protein is expressed in identifiable descending neurons in both uninjured and injured animals. These findings suggest that Dyrk2 may participate in the regulation of spontaneous axonal regeneration promoted by GABA signalling through GABAB receptors expressed in descending neurons (Romaus-Sanjurjo et al., 2018).

### 3.2. Dyrk2 pharmacological inhibition reduces spontaneous axon regeneration in lampreys

Based on the expression data, we decided to treat larval sea lampreys after a complete SCI with the highly selective DYRK2 inhibitor LDN-192960 (Banerjee et al., 2019; Cuny et al., 2010; Cuny et al., 2012; Correa-Sáez et al., 2020; Wei et al., 2022). LDN-192960 occupies the ATP-binding pocket of DYRK2 (Banerjee et al., 2019).

In pilot experiments, treatment with LDN-192960 at concentrations of 50 µM and 25 µM produced signs of toxicity, including oedemas and depigmentation, and resulted in abnormally high mortality rates in treated larvae (not shown). Therefore, we decided to reduce the concentration to 12.5 µM. Treatment at 12.5 µM (3 times per week for the first 2 wpl; Fig. 2a) did not produce detectable signs of toxicity, and all animals survived to the designated experimental endpoint (10 wpl).

**Figure 2.**
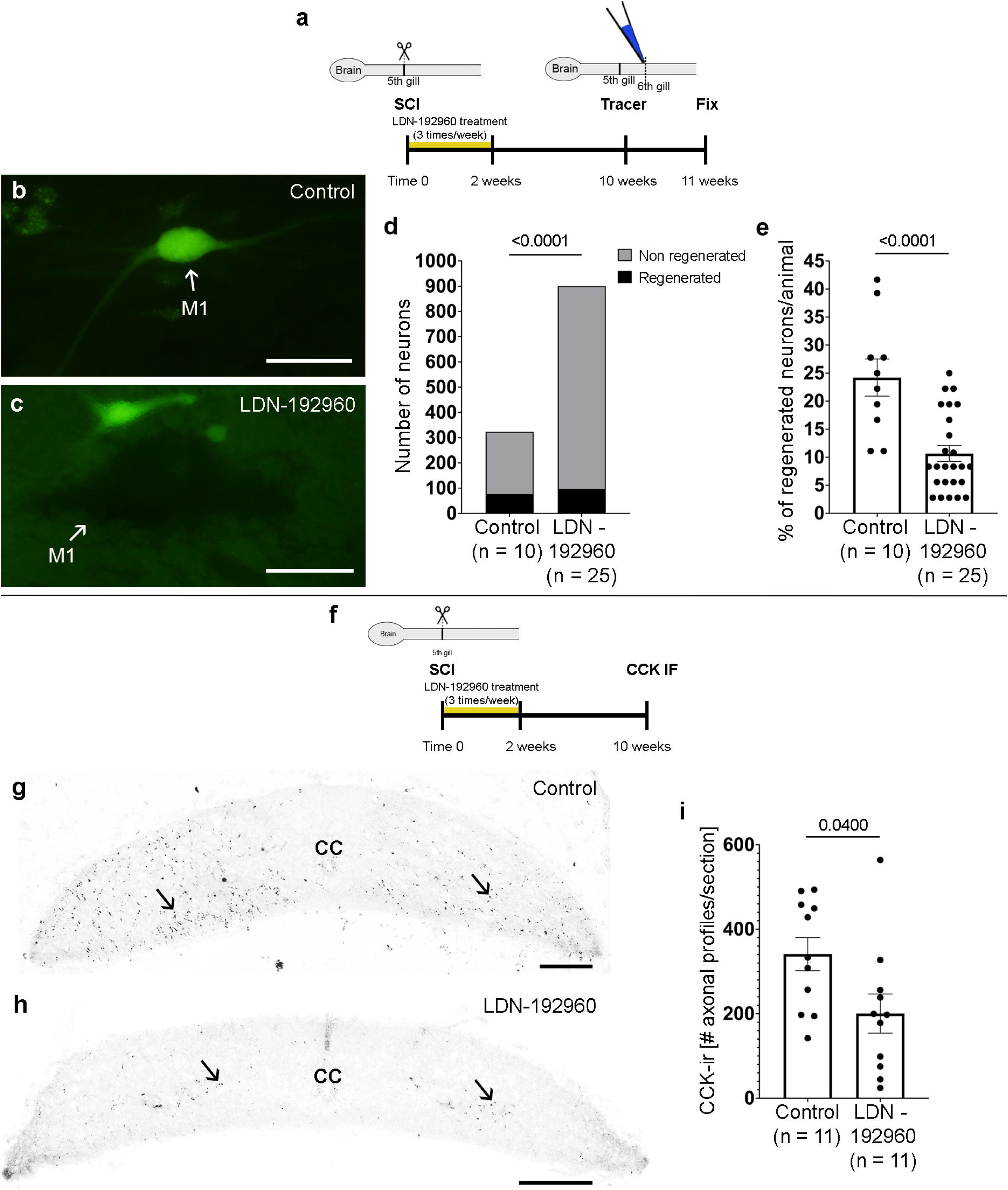
Pharmacological inhibition of Dyrk2 reduces spontaneous axonal regeneration after complete SCI in larval sea lampreys. (a) Schematic representation of the experimental protocol used to assess axonal regeneration of individually identifiable descending neurons. Larval sea lampreys underwent a complete SCI at the level of the fifth gill and were treated with the Dyrk2 inhibitor LDN-192960 (12.5 µM) or vehicle (DMSO) three times per week during the first 2 weeks post-lesion (wpl). At 10 wpl, Neurobiotin was applied 5 mm caudal to the original lesion site, and animals were fixed 1 week later for analysis of retrogradely labelled regenerated neurons. (b, c) Representative confocal photomicrographs of whole-mounted brains showing Neurobiotin-labelled regenerated descending neurons in control (b) and LDN-192960-treated (c) animals. Arrows indicate the position of the identifiable M1 neuron, which is retrogradely labelled in the control animal (b) but not in the LDN-192960-treated animal (c). (d) Quantification of the total number of regenerated (black) and non-regenerated (grey) identifiable descending neurons in control (n = 10) and LDN-192960-treated (n = 25) animals (Fisher’s exact test; p < 0.0001). (e) Quantification of the percentage of regenerated identifiable descending neurons per animal in control (24.21 ± 3.31%) and LDN-192960-treated (10.65 ± 1.41%) groups. Each dot represents one animal. LDN-192960 treatment significantly reduced axonal regeneration compared with controls (Unpaired t-test; p < 0.0001). (f) Schematic representation of the experimental protocol used to assess regeneration of CCK-ir descending axons. Animals received the same treatment described in (a) and were processed for CCK immunofluorescence at 10 wpl. (g, h) Representative confocal photomicrographs of transverse spinal cord sections at the level of the sixth gill showing CCK-ir axonal profiles in control (g) and LDN-192960-treated (h) animals. Arrows indicate examples of CCK-ir axonal profiles. cc, central canal. (i) Quantification of the mean number of CCK-ir axonal profiles per spinal cord section in control (n = 11; 341.1 ± 39.15 regenerated profiles) and LDN-192960-treated (n = 11; 200.4 ± 46.18 regenerated profiles) animals. Each dot represents one animal. LDN-192960 treatment significantly reduced the number of regenerated CCK-ir axonal profiles compared with controls (Mann-Whitney test; p = 0.04). Data in (e) and (i) are presented as mean ± SEM. Scale bars: b, c: 100 µm; g, h: 75 µm.

At 10 wpl, LDN-192960 treatment significantly reduced axonal regeneration of individually identifiable descending neurons (Fig. 2b-e). This reduction was evident both in the total number of regenerated identifiable neurons (Fig. 2d) and in the percentage of regenerated identifiable descending neurons per animal (Fig. 2e). In an independent experimental series, the same LDN-192960 treatment paradigm (12.5 µM, 3 times per week during the first 2 wpl) also significantly reduced the regeneration of CCKergic descending axons at the level of the 6^th^ gill at 10 wpl (Fig. 2f-i). Interestingly, pharmacological inhibition of Dyrk2 at 12.5 µM did not affect gross swimming performance in lamprey larvae, as treated animals displayed comparable swimming distance to DMSO controls (Suppl. Fig. 1).

Overall, these results suggest that Dyrk2 activity is required for spontaneous axonal regeneration in giant identifiable and neuropeptidergic descending neurons of the sea lamprey brainstem after complete SCI.

### 3.3. Dyrk2 genetic inhibition in descending neurons reduces spontaneous axon regeneration in lampreys

Although LDN-192960 displays high selectivity for DYRK2, it has also been reported to inhibit the kinase haspin (Banerjee et al., 2019), raising the possibility of off-target effects. Furthermore, in our experimental paradigm the drug was administered systemically by dissolving it in the tank water following injury. Consequently, this approach does not allow us to distinguish whether the observed reduction in axonal regeneration results from direct, neuron-intrinsic inhibition of Dyrk2 in descending neurons or from indirect systemic effects involving other cell types.

To address this limitation and validate the pharmacological findings, we employed a translation-blocking morpholino targeting Dyrk2 (Suppl. Fig. 2a). The morpholino was applied locally at the lesion site, from where it is retrogradely transported only to the soma of injured descending neurons. This strategy enables selective knockdown of Dyrk2 in axotomized descending neurons, thereby minimizing systemic and off-target effects. By restricting Dyrk2 reduction to the regenerating neurons themselves, this approach allows us to specifically test the neuron-intrinsic requirement of Dyrk2 for axonal regeneration after complete SCI.

To confirm the effectiveness of the morpholino approach, we first performed anti-Dyrk2 immunofluorescence analysis. As described above, fluorescence intensity was quantified in transverse sections of the identifiable M1, M2 and M3 descending neurons. At 4 wpl, Dyrk2 morpholino-treated neurons exhibited a significant reduction in anti-Dyrk2 fluorescence intensity compared to control morpholino-treated neurons (Suppl. Fig. 2b-e), indicating a sustained decrease in Dyrk2 protein expression in descending neurons after complete SCI.

At 10 wpl, Dyrk2 morpholino treatment resulted in a significant reduction in axonal regeneration of individually identifiable descending neurons (Fig. 3a-e). This decrease was evident both in the total number of regenerated identifiable neurons (Fig. 3d) and in the percentage of regenerated identifiable descending neurons per animal (Fig. 3e) compared to control morpholino-treated larvae.

**Figure 3.**
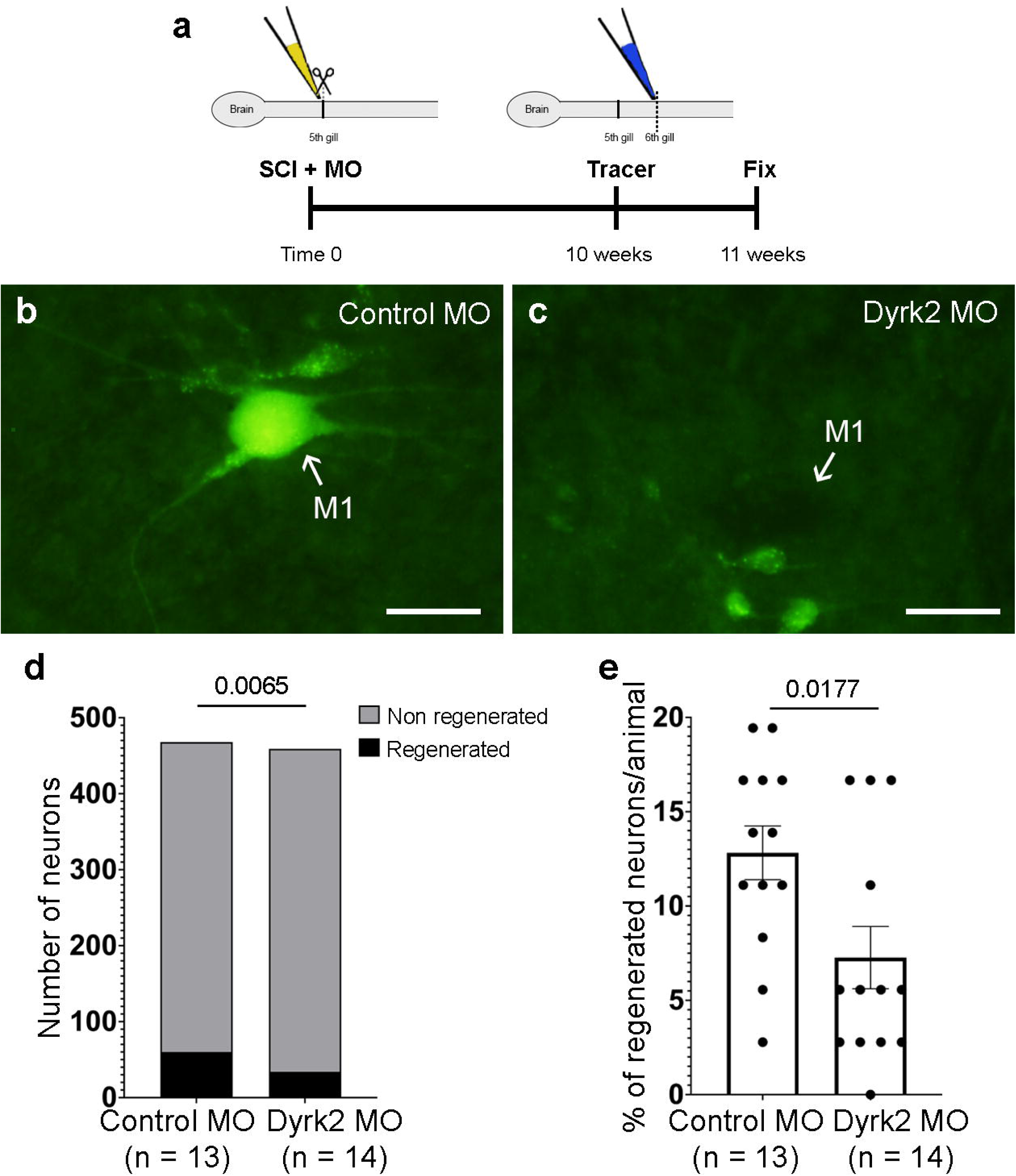
Dyrk2 knockdown in descending neurons reduces spontaneous axonal regeneration after complete SCI in larval sea lampreys. (a) Schematic representation of the experimental protocol. Larval sea lampreys underwent a complete SCI at the level of the 5^th^ gill, and either a control morpholino (Control MO) or a translation-blocking Dyrk2 morpholino (Dyrk2 MO) was applied to the rostral stump of the transected spinal cord immediately after injury. At 10 wpl, Neurobiotin was applied 5 mm caudal to the original lesion site, and animals were fixed 1 week later to assess axonal regeneration by retrograde labelling of identifiable descending neurons. (b, c) Representative confocal photomicrographs of whole-mounted brains showing Neurobiotin-labelled regenerated descending neurons in Control MO-treated (b) and Dyrk2 MO-treated (c) animals. Arrows indicate the position of the identifiable M1 neuron, which is retrogradely labelled in the control animal (b) but not in the Dyrk2 MO-treated animal (c). (d) Quantification of the total number of regenerated (black) and non-regenerated (grey) identifiable descending neurons in Control MO-treated (n = 13) and Dyrk2 MO-treated (n = 14) animals. Dyrk2 knockdown significantly reduced the proportion of regenerated neurons compared with controls (Fisher’s exact test; p = 0.0065). (e) Quantification of the percentage of regenerated identifiable descending neurons per animal in Control MO-treated (12.82 ± 1.43%) and Dyrk2 MO-treated (7.27 ± 1.65%) groups. Each dot represents one animal. Dyrk2 knockdown significantly reduced axonal regeneration compared with controls (Unpaired t-test; p = 0.0177). Data in (e) are presented as mean ± SEM. Scale bars: b, c: 75 µm.

Overall, both pharmacological inhibition and neuron-specific knockdown approaches consistently indicate that Dyrk2 plays a cell-autonomous and essential role in promoting spontaneous axonal regeneration of descending neurons after complete SCI in lampreys.

### 3.4. Dyrk2 pharmacological inhibition reduces spontaneous regeneration of the axonal bridge in zebrafish

To test whether Dyrk2 plays an evolutionarily conserved role in promoting spontaneous axonal regeneration in regenerating vertebrates, we moved to the zebrafish model of complete SCI at 3 dpf. This model also offers a rapid way to analyse spontaneous axonal regeneration (only 2 days after injury) in toto with the ease zebrafish offers to obtain a greater number of animals.

First, we took advantage of publicly available single-cell RNA-seq data of embryonic/larval zebrafish (up to 120 hpf) from the Daniocell atlas (Sur et al., 2023). These transcriptomic data revealed widespread expression of the *dyrk2* mRNA in cells of the “Neural” and “Spinal cord/glial” clusters (Suppl. Fig. 3a). Moreover, *dyrk2* shows one of the highest correlations of expression (top 9) in the “Neural” cluster with the neuronal marker *elavl3* (r = 0.057). This single-cell RNA-seq data is consistent with previous in situ hybridization results showing widespread expression of the *dyrk2* mRNA in the 28 hpf zebrafish central nervous system (Tanaka et al., 2012).

Based on this expression data we decided to test the effects of LDN-192960 treatment on the spontaneous regeneration of the axonal bridge after a complete SCI in 3 dpf larvae. At 2 dpl, LDN-192960-treated 5 dpf larvae, both at 10 and 5 µM, showed a significant reduction in the spontaneous regeneration of the axonal bridge as compared to DMSO controls (Fig. 4a-e). Pharmacological inhibition of Dyrk2 at 10 µM did not affect gross swimming performance in zebrafish larvae, as treated animals displayed comparable swimming distance to DMSO controls (Suppl. Fig. 3b).

**Figure 4.**
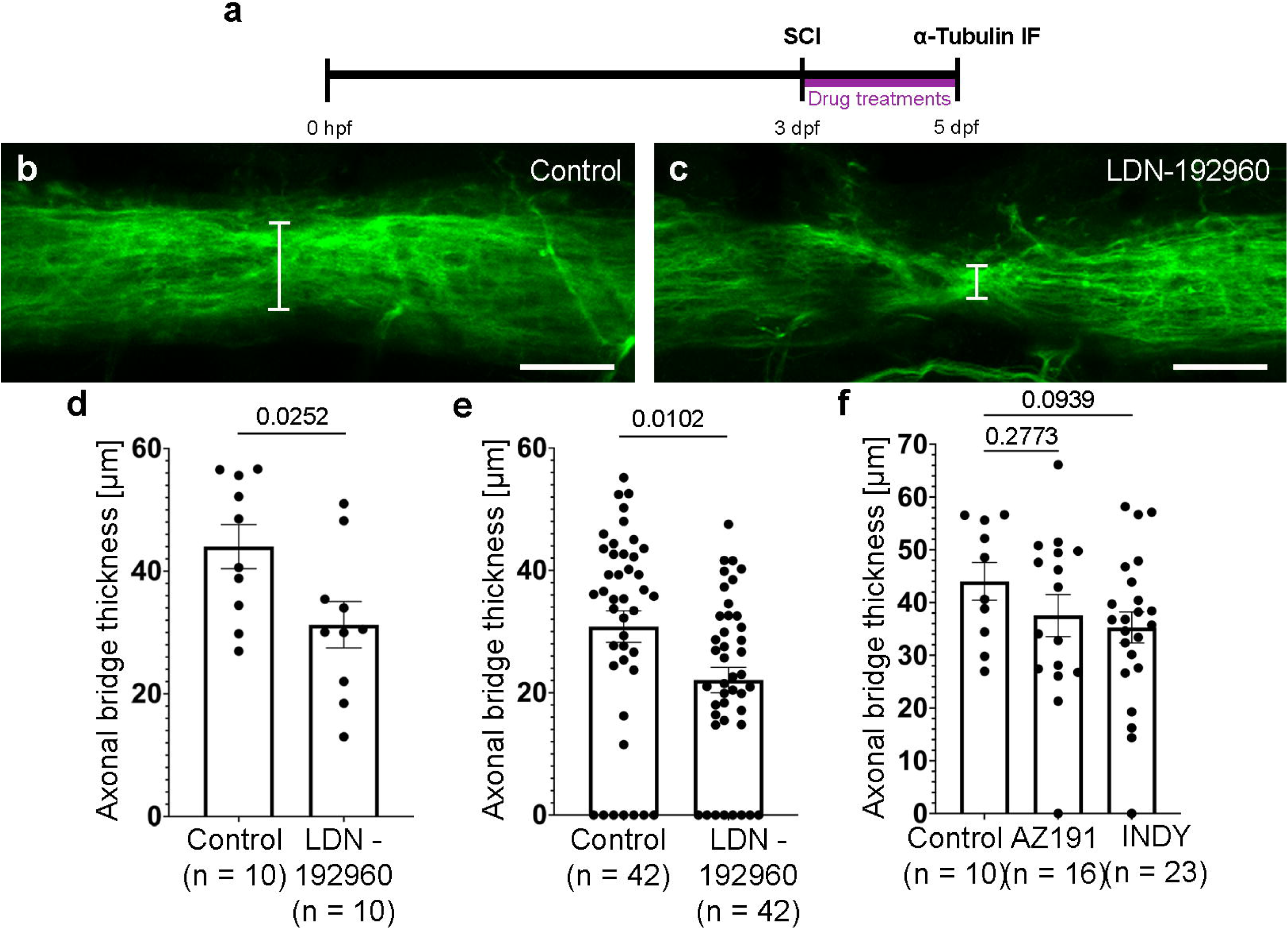
Pharmacological inhibition of Dyrk2 reduces spontaneous axonal bridge regeneration after complete SCI in larval zebrafish. (a) Schematic representation of the experimental protocol. Zebrafish larvae underwent a complete SCI at 3 dpf and were treated with kinase inhibitors or vehicle (DMSO) for 2 days following SCI. At 5 dpf (2 dpl), larvae were processed for whole-mount acetylated α-tubulin immunofluorescence to assess axonal bridge regeneration across the lesion site. (b, c) Representative confocal photomicrographs showing acetylated α-tubulin-immunoreactive axons crossing the lesion site in control (b) and LDN-192960-treated (c) larvae. White brackets indicate the dorsoventral thickness of the regenerated axonal bridge at its narrowest point. (d, e) Quantification of axonal bridge thickness in control and LDN-192960-treated larvae at concentrations of 10 µM (d; control, n = 10, 44.01 ± 3.59 µm; LDN-192960, n = 10, 31.27 ± 3.78 µm) and 5 µM (e; control, n = 42, 30.82 ± 2.58 µm; LDN-192960, n = 42, 22.09 ± 2.09 µm). Treatment with LDN-192960 significantly reduced axonal bridge thickness at both concentrations compared with controls (Unpaired t-tests; p = 0.0252 and p = 0.0102, respectively). (f) Quantification of axonal bridge thickness in control larvae (n = 10, 44.01 ± 3.59 µm) and larvae treated with the DYRK1A/1B inhibitors AZ191 (n = 16, 37.55 ± 3.99 µm) or INDY (n = 23; 35.26 ± 2.94 µm). Neither treatment significantly affected axonal bridge regeneration compared with controls (Unpaired t-tests; p = 0.2773 and p = 0.0939, respectively). Each dot represents one larva. Data are presented as mean ± SEM. Scale bars: b, c: 30 µm.

Importantly, treatments (at 10 µM) with the DYRK1A/B inhibitors AZ191 and INDY did not affect the spontaneous regeneration of the axonal bridge after a complete SCI as compared to DMSO controls (Fig. 4f).

Overall, these data demonstrate that Dyrk2 activity is required for efficient spontaneous axonal bridge regeneration after complete SCI in zebrafish larvae. Notably, the absence of any effect following treatment with the DYRK1A/B inhibitors further underscores the specificity of this response to Dyrk2 activity rather than reflecting a general requirement for Dyrk family kinases.

### 3.5. Generation of zebrafish *dyrk2* crispants

As in the case of larval sea lampreys, we decided to confirm the pharmacological data in zebrafish by performing a genetic inhibition generating *dyrk2* crispants (F0 somatic mutants). To generate a functional knockout of the *dyrk2* gene in zebrafish, we designed three sgRNAs (named sgRNA1, sgRNA2, and sgRNA3) targeting exon 3, the final coding exon shared by all annotated *dyrk2* isoforms. This exon was chosen for its strategic location at the 3′ end of the *dyrk2***-**203 transcript (Suppl. Fig. 4a), encoding the C-terminal region of the protein, including the start of the conserved serine/threonine kinase domain (S_TKc). sgRNAs were selected using the CRISPRscan platform, prioritizing those with high predicted on-target efficiency, minimal off-target potential, and proximity to functionally relevant protein domains. The genomic positions of the guides, their respective Cas9 cleavage sites, and the PCR primer binding sites used for amplification are shown in Supplementary Figure 4b. sgRNA1 and sgRNA3 are located within 3 bp of each other, with partially overlapping target sequences, while sgRNA2 targets a more distal region of exon 3. Each sgRNA was first tested individually by injecting ribonucleoprotein (RNP) complexes into one-cell stage embryos. At 72 hpf, editing efficiency was assessed using heteroduplex mobility assays on native polyacrylamide gels, followed by Sanger sequencing. Clear heteroduplex patterns were observed in embryos injected with sgRNA1 or sgRNA3, while sgRNA2 showed negligible or no editing activity (not shown). These observations were corroborated by ICE (Inference of CRISPR Edits) analysis. ICE scores revealed that sgRNA1 achieved high editing efficiency (∼60%), sgRNA3 showed moderate editing (∼30–40%), and sgRNA2 was largely ineffective (Suppl. Fig. 4c). Based on these results, sgRNA1 and sgRNA3 were selected for co-injection to increase editing efficiency and promote the generation of deletions.

The predicted Cas9 cleavage sites for sgRNA1 and sgRNA3 correspond to codons for amino acids 197 and 199, respectively, located just upstream of the S_TKc domain, which begins at residue 220. Thus, frameshift mutations induced by these guides are expected to truncate the protein before the kinase domain. This was supported by domain prediction analysis using SMART, which confirmed that most edited variants retained only a short N-terminal region with no identifiable functional domains (Suppl. Fig. 4d). An alignment of the most common editing outcomes is presented in Supplementary Figure 4e, showing a range of indels including shorter deletions (1–5 bp), longer deletions (up to 29 bp), and rare insertions. Notably, ICE analysis predicted that most editing events would result in loss of Dyrk2 function.

To evaluate the effectiveness of the dual-guide strategy, one-cell stage embryos were co-injected with Cas9 protein and both sgRNA1 and sgRNA3. Control embryos were injected with Cas9 and a non-targeting GFP-sgRNA (Tsarouchas et al., 2018). Heteroduplex mobility assays performed on individual embryos revealed widespread editing in the co-injected group, characterized by clear band shifts and additional lower-migrating fragments consistent with the presence of large deletions (not shown). In contrast, control embryos consistently displayed a single unedited band. Sanger sequencing of PCR amplicons from individual co-injected embryos revealed overlapping peaks and evident indel signatures at the predicted Cas9 cut sites (Suppl. Fig. 4f). To quantify editing at the single-embryo level, ICE analysis was conducted on a subset of samples that yielded high-quality traces. The percentages of embryos with editing detected by ICE in the three injection groups were 100%, 75% and 88% (Suppl. Fig. 4g). A detailed summary of individual ICE results is presented in Supplementary Figure 4h, showing editing in all three injection groups, with similar editing efficiencies across groups.

### 3.6. Zebrafish *dyrk2* crispants show reduced spontaneous axon regeneration

At 4 dpf, somatic *dyrk2* mutants showed no differences in growth compared to control GFP gRNA/Cas9 injected larvae, as measured by body length and eye diameter (Fig. 5a-e). In addition, no signs of oedemas or depigmentation were observed in *dyrk2* crispants as compared to control GFP gRNA/Cas9 injected larvae. Together, these data indicate that somatic disruption of *dyrk2* does not cause overt developmental defects at this stage, validating this model as a suitable approach to investigate the specific role of *dyrk2* in axonal regeneration following SCI at 3 dpf.

**Figure 5.**
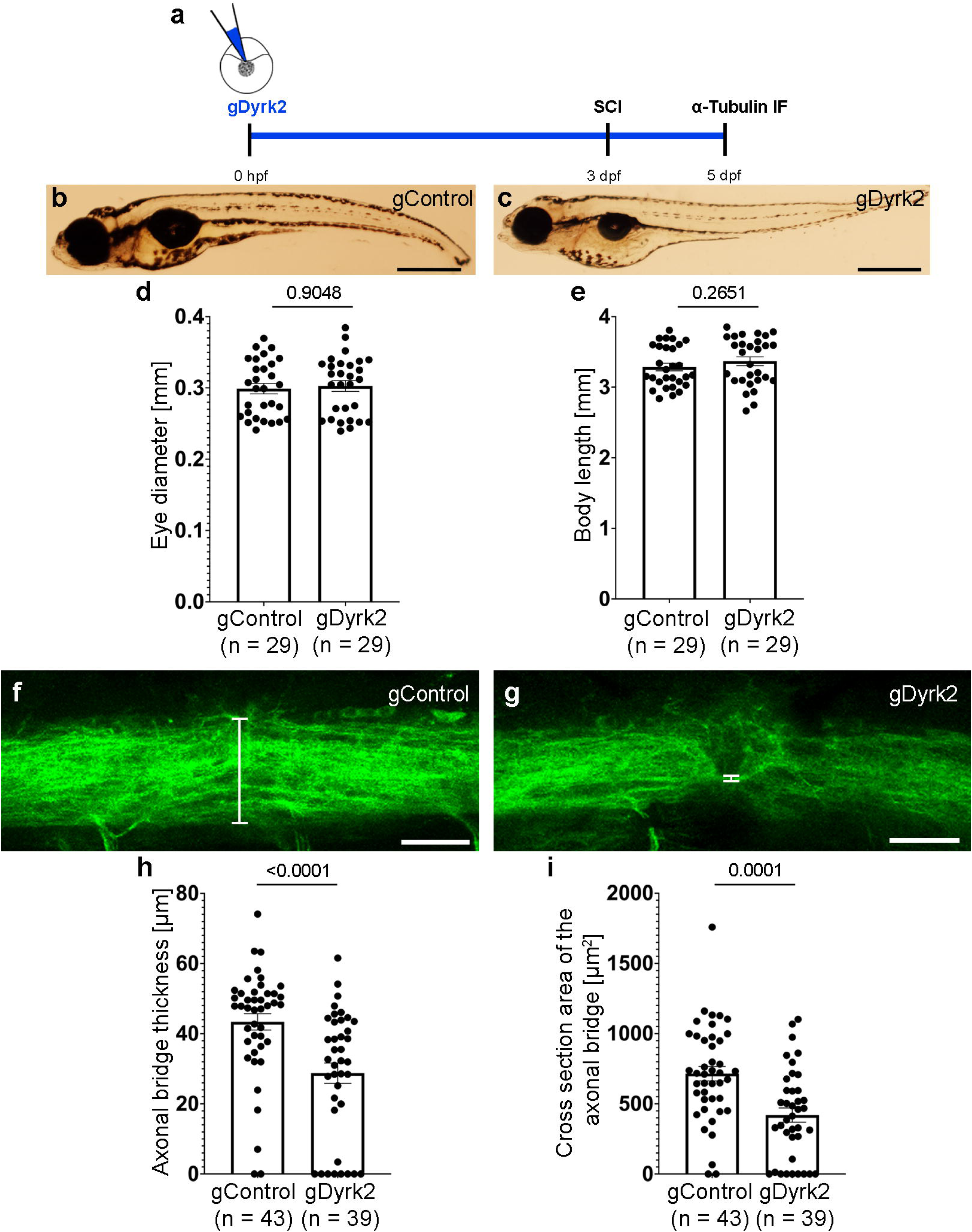
CRISPR/Cas9-mediated disruption of *dyrk2* reduces spontaneous axonal bridge regeneration after complete SCI in larval zebrafish. (a) Schematic representation of the experimental protocol. Zebrafish embryos were injected at the one-cell stage (0 hpf) with Cas9 protein and either the non-targeting control GFP-sgRNA (gControl) or sgRNAs 1 and 3 targeting *dyrk2* (gDyrk2). Larvae underwent a complete SCI at 3 dpf and were processed for whole-mount acetylated α-tubulin immunofluorescence at 5 dpf (2 dpl) to assess axonal bridge regeneration. (b, c) Representative bright-field photomicrographs of gControl (b) and gDyrk2 (c) larvae showing no obvious differences in gross morphology. (d, e) Quantification of eye diameter (d) and body length (e) in gControl (body: 3.29 ± 0.05 mm; eye: 0.30 ± 0.007 mm) and gDyrk2 (body: 3.37 ± 0.06 mm; eye: 0.302 ± 0.007 mm) 4 dpf larvae (n = 29 per group). No significant differences were observed between groups in either eye diameter (Mann-Whitney test; p = 0.9048) or body length (Mann-Whitney test; p = 0.2651). (f, g) Representative confocal photomicrographs showing acetylated α-tubulin-immunoreactive axons crossing the spinal cord lesion site in gControl (f) and gDyrk2 (g) larvae. White brackets indicate the dorsoventral thickness of the regenerated axonal bridge at its narrowest point. (h, i) Quantification of axonal bridge thickness (h) and cross-sectional area (i) in gControl (n = 43; thickness: 43.38 ± 2.34 µm; area: 714.9 ± 51.93 µm^2^) and gDyrk2 (n = 39; thickness: 28.76 ± 2.90 µm; area: 419.9 ± 51.06 µm^2^) larvae. CRISPR/Cas9-mediated disruption of *dyrk2* significantly reduced both axonal bridge thickness (Mann-Whitney test; p < 0.0001) and cross-sectional area (Unpaired t-test; p = 0.0001) compared with controls. Each dot represents one larva. Data are presented as mean ± SEM. Scale bars: b, c: 1 mm; f, g: 30 µm.

At 2 dpl, *dyrk2* crispants showed a significant reduction in the spontaneous regeneration of the axonal bridge as compared to control GFP gRNA/Cas9 injected larvae (Fig. 5a, f-i). This reduction was evident both when measuring axonal bridge thickness (Fig. 5h) and cross-sectional area of the bridge (Fig. 5i).

Together with the data obtained in lampreys and the pharmacological data in zebrafish, these genetic results demonstrate that Dyrk2 plays a functional and evolutionarily conserved role in promoting axonal regeneration after SCI in regenerating vertebrates, as its inhibition, knockdown or loss significantly impairs axonal regeneration without broadly affecting larval development.

## 4. Discussion

Our study identifies the protein kinase Dyrk2 as a conserved regulator of spontaneous axonal regeneration after complete SCI in lampreys and zebrafish. Pharmacological inhibition reduced regeneration of identifiable descending neurons and CCKergic axons in lampreys and impaired axonal bridge formation in zebrafish. Morpholino-mediated knockdown also reduced axonal regeneration of identifiable descending neurons in lampreys, while CRISPR/Cas9-mediated disruption of *dyrk2* impaired axonal bridging in zebrafish. The agreement between these approaches in two phylogenetically distant vertebrates supports a requirement for Dyrk2 in efficient endogenous axonal repair. Whether this shared requirement involves the same downstream substrates in both species remains to be determined.

The lamprey experiments provide evidence for a cell/neuron-autonomous mechanism underlying the role of Dyrk2 in spinal cord regeneration. Delivery of a translation-blocking morpholino at the lesion site reduced Dyrk2 immunoreactivity in identifiable descending neurons and decreased the proportion of neurons whose axons regenerated at least 5 mm beyond the original transection. These findings confirm the pharmacological data and support a neuron-intrinsic role for Dyrk2. The concordant reduction in CCKergic axonal profiles after pharmacological inhibition extends the anatomical evidence beyond the individually identifiable giant neurons to neurons with more typical small-calibre axons.

Convergence with the genetic experiments is especially valuable because LDN-192960 can also inhibit the haspin kinase (Banerjee et al., 2019; Wei et al., 2022). Moreover, our study provides validated and effective morpholino and sgRNA tools for the genetic manipulation of DYRK2 in lampreys and zebrafish, respectively, facilitating future investigations into its biological functions in these models. The absence of a detectable effect of the DYRK1A/1B inhibitors AZ191 and INDY provides additional pharmacological context and reveals a specific role for Dyrk2 within the Dyrk family in promoting axon regeneration.

Our findings also reveal Dyrk2 as a candidate mediator of pro-regenerative GABAergic signalling. We previously showed that GABA acting through GABAB receptors supports survival and regeneration of lamprey descending neurons after SCI, and that baclofen (GABAB agonist) treatment enhances axonal regeneration (Romaus-Sanjurjo et al., 2018, 2019). Our present qPCR results confirm the increase in brainstem *dyrk2* expression identified in our previous transcriptomic analysis of baclofen-treated injured lampreys (Sobrido-Cameán et al., 2020a). Together with the loss-of-function phenotypes, this association motivates testing whether Dyrk2 is required for baclofen-induced enhancement of regeneration. Combining baclofen treatment with neuronal Dyrk2 loss of function would provide a direct test of the proposed relationship. Baclofen has also improved locomotor recovery after SCI in mouse studies (de Sousa et al., 2023, 2025), providing a rationale to investigate whether Dyrk2 also contributes to its effects in mammals.

### 4.1. Open questions

A central mechanistic open question is which substrate or substrates Dyrk2 phosphorylates to support axonal regeneration. The translational repressor 4E-BP1 (Haghighat et al., 1995) is a compelling candidate. Dyrk2 directly phosphorylates 4E-BP1 at regulatory sites including Thr37/Thr46, Ser65 and Thr70 in biochemical and cell-based assays (Wei et al., 2022), suggesting a route through which it could relieve translational repression in injured neurons. The relevance of 4E-BP regulation to CNS repair is supported by evidence that its inhibition is necessary for PTEN deletion-induced optic nerve regeneration, although inhibition of 4E-BP alone is insufficient to induce regeneration (Yang et al., 2014). These findings warrant testing whether Dyrk2-dependent 4E-BP phosphorylation supports the biosynthetic demands of axon regrowth in lampreys and zebrafish. In pilot experiments, we tested two antibodies against 4E-BP1 phosphorylated at Thr37/46 in both lampreys and zebrafish, but neither yielded interpretable results in Western blotting or tissue staining under the conditions tested (not shown).

Notch signalling provides another candidate connection. Dyrk2 promotes phosphorylation-dependent, FBXW7-mediated degradation of the NOTCH1 intracellular domain in cultured cells through a mechanism requiring Thr2512 (Morrugares et al., 2020). Interestingly, in a previous study in lampreys, we showed that gamma-secretase inhibition reduced brainstem *hesb* expression and enhanced regeneration of identifiable descending neurons after complete SCI, consistent with an inhibitory contribution of Notch signalling (Sobrido-Cameán et al., 2020a). Dyrk2 could therefore support regeneration by limiting Notch activity. This hypothesis requires direct testing in injured neurons, because the DYRK2-NOTCH1 mechanism was established in a cancer-related cellular context. Measuring Notch intracellular-domain abundance and *hesb* expression after Dyrk2 manipulation, followed by testing whether selective Notch inhibition rescues the regeneration deficit caused by Dyrk2 loss, would help establish whether these pathways are functionally connected.

NDEL1 offers a potential link to the cytoskeletal remodelling required for axon extension. During neuronal morphogenesis, DYRK2 phosphorylates NDEL1 at Ser336, priming subsequent phosphorylation at Ser332 by GSK3β in a complex organized by the scaffold protein TARA. This sequential phosphorylation regulates F-actin dynamics and promotes axonal and dendritic growth and arborization (Woo et al., 2019). Whether this developmental mechanism is re-engaged after axotomy is unknown. Establishing conservation of the relevant phosphosites and testing phosphorylation-deficient NDEL1 variants in injured neurons would help determine whether this pathway contributes to regeneration. These experiments could distinguish a direct effect on the machinery of axon growth from broader changes in cellular physiology.

These candidates (or others) need not be mutually exclusive: Dyrk2 may coordinate translation, signalling and cytoskeletal responses through several substrates. Comparative phosphoproteomics after Dyrk2 loss of function, coupled to biochemical validation and substrate-specific rescue, would help identify the changes that are causally required for axonal regrowth. Rescue with wild-type versus kinase-inactive Dyrk2 would also clarify the contribution of catalytic activity.

Another open question concerns the relationship between anatomical repair and locomotor recovery. Despite reduced regeneration, LDN-192960-treated lampreys and zebrafish showed no detectable reduction in total swimming distance at the endpoints examined. Remaining regenerated connections may be sufficient for the tested behaviour, compensatory circuit changes may preserve gross swimming output, or the assays may lack sensitivity to more subtle deficits. These alternatives cannot be distinguished by total swimming distance alone. In a relevant study of spinal-transected lampreys, swimming speed did not correlate with the percentage of axon regeneration, whereas kinematic analysis revealed changes in body-wave amplitude, wavelength and frequency relative to uninjured controls (Fies et al., 2021). In zebrafish injured at a later larval stage than in our experiments, the magnitude of caudal movements recovered before the rate of change of body curvature fully recovered (Hossainian et al., 2022). Together, these studies provide a rationale for examining movement quality (swimming kinematics) alongside gross locomotor output in future work.

## 5. Concluding remarks

By linking loss of Dyrk2 function to impaired axonal regeneration in both lampreys and zebrafish, this study identifies a conserved requirement of this kinase for spontaneous repair after complete SCI. The neuronal knockdown experiments place Dyrk2 within the machinery supporting regenerative competence, while the cross-species findings provide a basis for testing its broader relevance to CNS repair. The next decisive steps are to 1) determine the targets phosphorylated by Dyrk2 to promote axon regeneration and 2) determine whether activating Dyrk2 or overexpressing the kinase can promote axonal regeneration in non-regenerating models, particularly in the adult mammalian CNS. Demonstrating this sufficiency would establish Dyrk2 as a potential means of extending regenerative capacity to the injured mammalian CNS.

## Supplementary Files

**Supplementary Figure 1.**
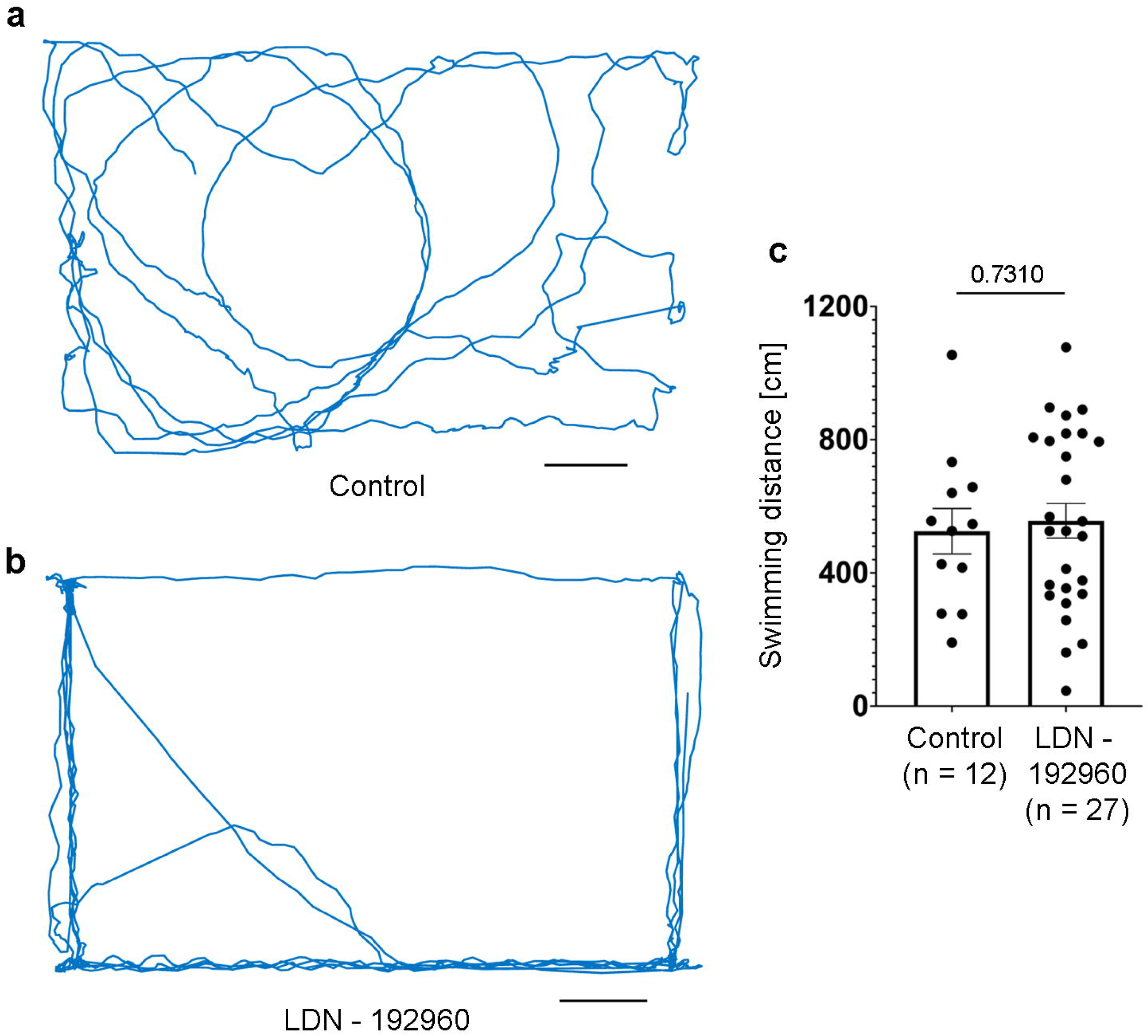
Pharmacological inhibition of Dyrk2 does not affect swimming performance after complete SCI in larval sea lampreys. (a, b) Representative swimming trajectories of control (DMSO-treated; a) and LDN-192960-treated (b) larval sea lampreys at 10 wpl. (c) Quantification of the total swimming distance travelled during 1-minute period in control (n = 12; 525.3 ± 68.12 cm) and LDN-192960-treated (n = 27; 556.6 ± 52.07 cm) animals. No significant differences in swimming distance were observed between groups (Unpaired t-test; p = 0.7310). Each dot represents one animal. Data are presented as mean ± SEM. Scale bars: a, b: 5 cm.

**Supplementary Figure 2.**
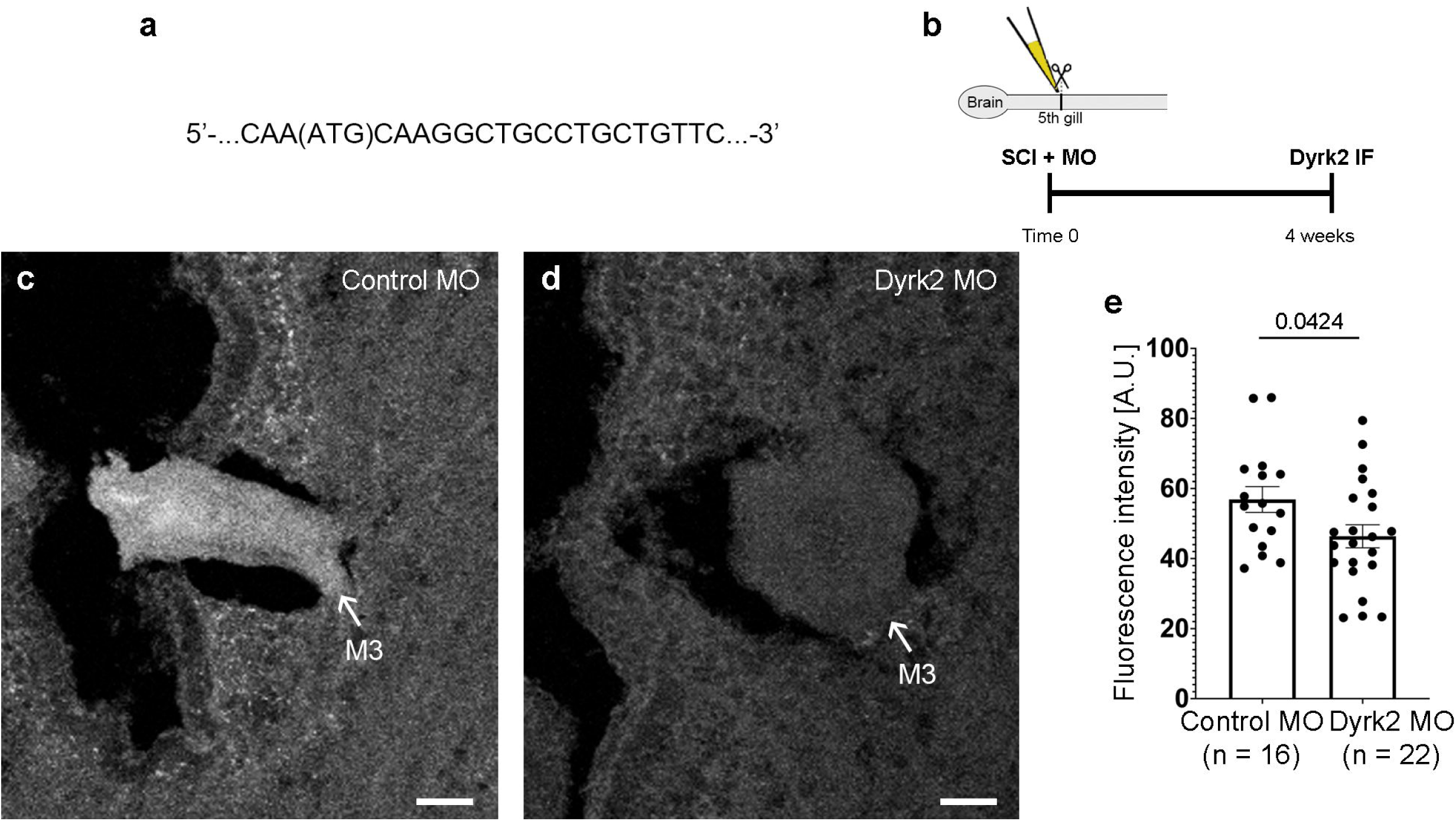
Dyrk2 morpholino treatment reduces Dyrk2 protein expression in identifiable descending neurons after complete SCI in larval sea lampreys. (a) Nucleotide sequence of the sea lamprey *dyrk2* mRNA surrounding the translation initiation codon (ATG), showing the target region of the translation-blocking Dyrk2 morpholino. (b) Schematic representation of the experimental protocol. Larval sea lampreys underwent a complete SCI at the level of the 5^th^ gill, and either the control morpholino (Control MO) or a translation-blocking Dyrk2 morpholino (Dyrk2 MO) was applied to the rostral stump of the transected spinal cord immediately after injury. Animals were processed for DYRK2 immunofluorescence at 4 wpl. (c, d) Representative confocal photomicrographs of transverse brain sections showing Dyrk2 immunoreactivity in the soma of the identifiable M3 descending neuron (arrows) in Control MO-treated (c) and Dyrk2 MO-treated (d) animals. Dyrk2 immunoreactivity is reduced in the Dyrk2 MO-treated neuron compared with the control. (e) Quantification of Dyrk2 immunofluorescence intensity in identifiable M1, M2 and M3 descending neurons from Control MO-treated (n = 16; 56.88 ± 3.69 a.u.) and Dyrk2 MO-treated (n = 22; 46.39 ± 3.29 a.u.) animals. Dyrk2 morpholino treatment significantly reduced Dyrk2 immunofluorescence intensity compared with controls (Unpaired t-test; p = 0.0424). Each dot represents one animal. Data are presented as mean ± SEM. Scale bars: c, d: 20 µm.

**Supplementary Figure 3.**
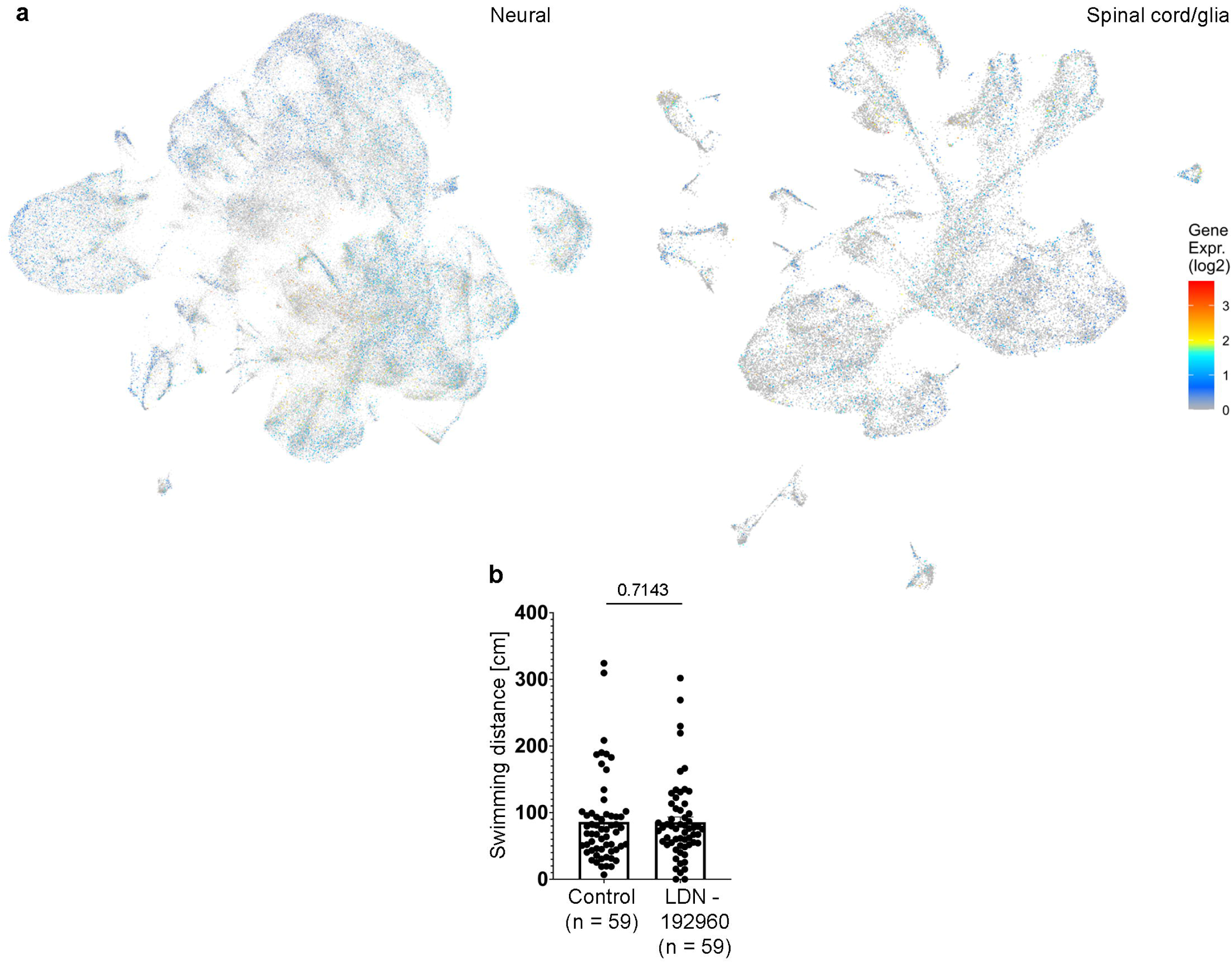
Expression of *dyrk2* in the developing zebrafish nervous system and effects of pharmacological Dyrk2 inhibition on swimming performance after complete SCI in larval zebrafish. (a) Visualization of *dyrk2* expression in the “Neural” (left) and “Spinal cord/glia” (right) cell clusters using publicly available scRNA-seq data from the Daniocell atlas of embryonic and larval zebrafish (Sur et al., 2023). Each dot represents an individual cell, and colours indicate *dyrk2* expression levels (log2 scale), ranging from low (grey) to high (red). *dyrk2* expression is detected in cells distributed throughout both clusters. (b) Quantification of the total swimming distance travelled by control (DMSO-treated; n = 59; 86.09 ± 8.44 cm) and LDN-192960-treated (n = 59; 85.73 ± 7.77 cm) zebrafish larvae at 5 dpf, corresponding to 2 days after complete SCI at 3 dpf. Larvae were treated with the DYRK2 inhibitor LDN-192960 (10 µM) or vehicle (DMSO) for 2 days following injury. Swimming activity was assessed after a 1 hour washout using an automated tracking system (Zebrabox) during alternating light and dark periods. No significant differences in total swimming distance were observed between groups (Mann-Whitney test; p = 0.7143). Each dot represents one larva. Data are presented as mean ± SEM.

**Supplementary Figure 4.**
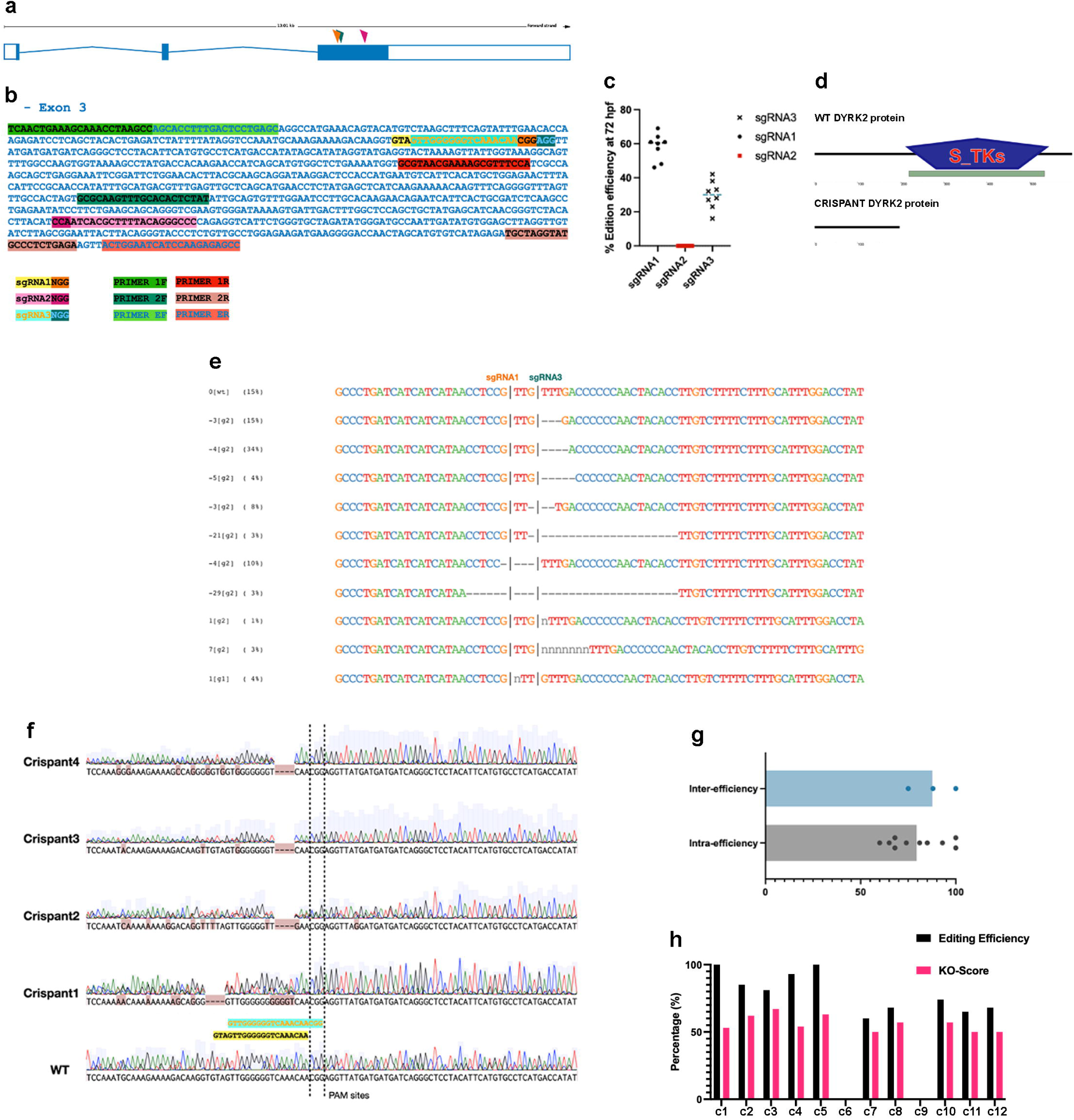
CRISPR/Cas9-mediated mutagenesis of the zebrafish *dyrk2* locus using closely spaced sgRNAs. (a) Schematic representation of the *dyrk2*-203 transcript (ENSDART00000177582), with sgRNA target sites indicated by coloured arrowheads (see b for colour codes). (b) Nucleotide sequence of *dyrk2* exon 3, showing the position of the sgRNA targets (sgRNA1, sgRNA2 and sgRNA3) and PAM sequences (underlined). Primer binding sites used for genotyping are also indicated. (c) Individual values and mean editing efficiencies for each sgRNA based on ICE analysis. (d) Predicted protein domain architecture of wild-type and crispant *dyrk2* proteins. In the wild-type (WT), the S_TKc kinase domain is fully preserved. In crispant embryos, predicted frameshifts and premature stop codons are expected to disrupt the domain structure. (e) Example alignment of representative CRISPR-induced alleles derived from ICE analysis. Alignment of representative CRISPR-induced mutations (colour-coded by target site) from crispant embryos, showing deletions, insertions, and combinations relative to the sgRNA1 and sgRNA3 cut sites. Percentages indicate the relative sequence contributions inferred by ICE from Sanger traces. (f) Representative Sanger sequencing chromatograms from 1 WT embryo and 4 embryos co-injected with sgRNA1 and sgRNA3 (crispants 1-4), showing peak shifts and signal disruption near the predicted Cas9 cleavage site (indicated by a red dashed line). (g) Assessment of editing at 72 hpf in embryos co-injected with sgRNA1 and sgRNA3. Each point labelled intra-efficiency is an individual ICE value. Each point labelled inter-efficiency is the percentage of embryos with editing detected by ICE in one injection group (n = 3 groups). Bars show the means of the displayed values. (h) ICE and KO scores were obtained by analysing Sanger sequencing data from individual embryos using the ICE tool. Bars represent the Editing Efficiency (black) and predicted knockout efficiency (KO Score, pink) for each sample. Labels correspond to embryo identifiers (*dyrk2* crispants, c1-c12). Only embryos with high-quality traces suitable for ICE analysis are shown.

## Author contributions: CRediT

LG-L: formal analysis, data curation, investigation, writing – review and editing

AS-L: formal analysis, data curation, investigation, writing – review and editing

GNS-D: formal analysis, data curation, investigation, writing – review and editing

DS-C: formal analysis, investigation, writing – review and editing

IH-N: investigation, writing – review and editing

AJA: formal analysis, investigation, writing-original draft

AQ-R: formal analysis, investigation, writing – review and editing

CN-G: formal analysis, investigation

DR: formal analysis, investigation, writing – review and editing

JP-F: formal analysis, investigation, writing-original draft

DR-S: formal analysis, investigation, writing – review and editing

LS: funding acquisition, resources, writing – review and editing

AB-I: conceptualization, funding acquisition, resources, supervision, writing-original draft

## References

Banerjee S, Wei T, Wang J, et al. Inhibition of dual-specificity tyrosine phosphorylation-regulated kinase 2 perturbs 26S proteasome-addicted neoplastic progression. Proc Natl Acad Sci U S A. 2019;116(49):24881–24891. doi:10.1073/pnas.1912033116

Barreiro-Iglesias A, Zhang G, Selzer ME, Shifman MI. Complete spinal cord injury and brain dissection protocol for subsequent wholemount in situ hybridization in larval sea lamprey. J Vis Exp. 2014;(92):e51494. Published 2014 Oct 14. doi:10.3791/51494

Chen J, Laramore C, Shifman MI. The expression of chemorepulsive guidance receptors and the regenerative abilities of spinal-projecting neurons after spinal cord injury. Neuroscience. 2017;341:95–111. doi:10.1016/j.neuroscience.2016.11.020

Cigliola V, Becker CJ, Poss KD. Building bridges, not walls: spinal cord regeneration in zebrafish. Dis Model Mech. 2020;13(5):dmm044131. Published 2020 May 27. doi:10.1242/dmm.044131

Correa-Sáez A, Jiménez-Izquierdo R, Garrido-Rodríguez M, Morrugares R, Muñoz E, Calzado MA. Updating dual-specificity tyrosine-phosphorylation-regulated kinase 2 (DYRK2): molecular basis, functions and role in diseases. Cell Mol Life Sci. 2020;77(23):4747–4763. doi:10.1007/s00018-020-03556-1

Cragg JJ, Tong B, Jutzeler CR, et al. A Longitudinal Study of the Neurologic Safety of Acute Baclofen Use After Spinal Cord Injury. Neurotherapeutics. 2019;16(3):858–867. doi:10.1007/s13311-019-00713-8

Cuny GD, Robin M, Ulyanova NP, et al. Structure-activity relationship study of acridine analogs as haspin and DYRK2 kinase inhibitors. Bioorg Med Chem Lett. 2010;20(12):3491–3494.

Cuny GD, Ulyanova NP, Patnaik D, et al. Structure-activity relationship study of beta-carboline derivatives as haspin kinase inhibitors. Bioorg Med Chem Lett. 2012;22(5):2015–2019. doi:10.1016/j.bmcl.2012.01.028

de Sousa N, Correia-Silva A, Pinho AG, et al. Baclofen modulates the immune response after spinal cord injury with locomotor benefits. Br J Pharmacol. 2025;182(8):1783–1802. doi:10.1111/bph.17438

de Sousa N, Pinho AG, Monteiro S, et al. Acute baclofen administration promotes functional recovery after spinal cord injury. Spine J. 2023;23(3):379–391. doi:10.1016/j.spinee.2022.09.007

de Sousa N, Robledo D, González-Llera L, et al. Spinal cord RNA-seq data after a baclofen treatment in mice with a spinal cord injury. Data Brief. 2022b;46:108809. doi:10.1016/j.dib.2022.108809

de Sousa N, Santos D, Monteiro S, Silva N, Barreiro-Iglesias A, Salgado AJ. Role of Baclofen in Modulating Spasticity and Neuroprotection in Spinal Cord Injury. J Neurotrauma. 2022a;39(3-4):249–258. doi:10.1089/neu.2020.7591

El-Daher F, Becker CG. Neural circuit reorganisation after spinal cord injury in zebrafish. Curr Opin Genet Dev. 2020;64:44–51. doi:10.1016/j.gde.2020.05.017

Fernández-López B, Valle-Maroto SM, Barreiro-Iglesias A, Rodicio MC. Neuronal release and successful astrocyte uptake of aminoacidergic neurotransmitters after spinal cord injury in lampreys. Glia. 2014;62(8):1254–1269. doi:10.1002/glia.22678

Fies J, Gemmell BJ, Fogerson SM, Morgan JR, Tytell ED, Colin SP. Swimming kinematics and performance of spinal transected lampreys with different levels of axon regeneration. J Exp Biol. 2021;224(21):jeb242639. doi:10.1242/jeb.242639

Fogerson SM, van Brummen AJ, Busch DJ, et al. Reducing synuclein accumulation improves neuronal survival after spinal cord injury. Exp Neurol. 2016;278:105–115. doi:10.1016/j.expneurol.2016.02.004

González-Llera L, Arana ÁJ, Sánchez L, Alvarez-Lorenzo C, Barreiro-Iglesias A. Isothermal calorimetry reveals that successful regeneration after a spinal cord injury in larval zebrafish is associated with an increase in energy expenditure. Biochim Biophys Acta Bioenerg. 2024a;1865(4):149498. doi:10.1016/j.bbabio.2024.149498

González-Llera L, Santos-Durán GN, Sobrido-Cameán D, Núñez-González C, Pérez-Fernández J, Barreiro-Iglesias A. Spontaneous regeneration of cholecystokinergic reticulospinal axons after a complete spinal cord injury in sea lampreys. Comput Struct Biotechnol J. 2024b;23:347–357. doi:10.1016/j.csbj.2023.12.014

González-Llera L, Sobrido-Cameán D, Santos-Durán GN, Barreiro-Iglesias A. Full regeneration of descending corticotropin-releasing hormone axons after a complete spinal cord injury in lampreys. Comput Struct Biotechnol J. 2022;20:5690–5697. doi:10.1016/j.csbj.2022.10.020

Haghighat A, Mader S, Pause A, Sonenberg N. Repression of cap-dependent translation by 4E-binding protein 1: competition with p220 for binding to eukaryotic initiation factor-4E. EMBO J. 1995;14(22):5701–5709. doi:10.1002/j.1460-2075.1995.tb00257.x

Hossainian D, Shao E, Jiao B, et al. Quantification of functional recovery in a larval zebrafish model of spinal cord injury. J Neurosci Res. 2022;100(11):2044–2054. doi:10.1002/jnr.25118

Hu J, Zhang G, Rodemer W, Jin LQ, Shifman M, Selzer ME. The role of RhoA in retrograde neuronal death and axon regeneration after spinal cord injury. Neurobiol Dis. 2017;98:25–35. doi:10.1016/j.nbd.2016.11.006

John N, Kolb J, Wehner D. Mechanical spinal cord transection in larval zebrafish and subsequent whole-mount histological processing. STAR Protoc. 2022;3(1):101093. Published 2022 Jan 17. doi:10.1016/j.xpro.2021.101093

Mathis A, Mamidanna P, Cury KM, et al. DeepLabCut: markerless pose estimation of user-defined body parts with deep learning. Nat Neurosci. 2018;21(9):1281–1289. doi:10.1038/s41593-018-0209-y

Moreno R, Banerjee S, Jackson AW, et al. The stress-responsive kinase DYRK2 activates heat shock factor 1 promoting resistance to proteotoxic stress. Cell Death Differ. 2021;28(5):1563–1578. doi:10.1038/s41418-020-00686-8

Morrugares R, Correa-Sáez A, Moreno R, et al. Phosphorylation-dependent regulation of the NOTCH1 intracellular domain by dual-specificity tyrosine-regulated kinase 2. Cell Mol Life Sci. 2020;77(13):2621–2639. doi:10.1007/s00018-019-03309-9

Ohnmacht J, Yang Y, Maurer GW, et al. Spinal motor neurons are regenerated after mechanical lesion and genetic ablation in larval zebrafish. Development. 2016;143(9):1464–1474. doi:10.1242/dev.129155

Rodicio MC, Barreiro-Iglesias A. Las lampreas como modelo animal en estudios de regeneración tras lesión medular [Lampreys as an animal model in regeneration studies after spinal cord injury]. Rev Neurol. 2012;55(3):157–166.

Romaus-Sanjurjo D, Ledo-García R, Fernández-López B, et al. GABA promotes survival and axonal regeneration in identifiable descending neurons after spinal cord injury in larval lampreys. Cell Death Dis. 2018;9(6):663. Published 2018 Jun 28. doi:10.1038/s41419-018-0704-9

Romaus-Sanjurjo D, Rodicio MC, Barreiro-Iglesias A. Gamma-aminobutyric acid (GABA) promotes recovery from spinal cord injury in lampreys: role of GABA receptors and perspective on the translation to mammals. Neural Regen Res. 2019;14(10):1695–1696. doi:10.4103/1673-5374.257515

Santos-Durán GN, Barreiro-Iglesias A. Roles of dual specificity tyrosine-phosphorylation-regulated kinase 2 in nervous system development and disease. Front Neurosci. 2022;16:994256. Published 2022 Sep 8. doi:10.3389/fnins.2022.994256

Schindelin J, Arganda-Carreras I, Frise E, et al. Fiji: an open-source platform for biological-image analysis. Nat Methods. 2012;9(7):676–682. Published 2012 Jun 28. doi:10.1038/nmeth.2019

Slepak TI, Salay LD, Lemmon VP, Bixby JL. Dyrk kinases regulate phosphorylation of doublecortin, cytoskeletal organization, and neuronal morphology. Cytoskeleton (Hoboken). 2012;69(7):514–527. doi:10.1002/cm.21021

Sobrido-Cameán D, Barreiro-Iglesias A. Morpholino studies shed light on the signaling pathways regulating axon regeneration in lampreys. Neural Regen Res. 2022;17(7):1475–1477. doi:10.4103/1673-5374.330597

Sobrido-Cameán D, Robledo D, Romaus-Sanjurjo D, et al. Inhibition of Gamma-Secretase Promotes Axon Regeneration After a Complete Spinal Cord Injury. Front Cell Dev Biol. 2020a;8:173. doi:10.3389/fcell.2020.00173

Sobrido-Cameán D, Robledo D, Sánchez L, Rodicio MC, Barreiro-Iglesias A. Serotonin inhibits axonal regeneration of identifiable descending neurons after a complete spinal cord injury in lampreys. Dis Model Mech. 2019;12(2):dmm037085. doi:10.1242/dmm.037085

Sobrido-Cameán D, Yáñez-Guerra LA, Robledo D, et al. Cholecystokinin in the central nervous system of the sea lamprey Petromyzon marinus: precursor identification and neuroanatomical relationships with other neuronal signalling systems. Brain Struct Funct. 2020b;225(1):249–284. doi:10.1007/s00429-019-01999-2

Sur A, Wang Y, Capar P, Margolin G, Prochaska MK, Farrell JA. Single-cell analysis of shared signatures and transcriptional diversity during zebrafish development. Dev Cell. 2023;58(24):3028–3047.e12. doi:10.1016/j.devcel.2023.11.001

Tanaka H, Morimura R, Ohshima T. Dpysl2 (CRMP2) and Dpysl3 (CRMP4) phosphorylation by Cdk5 and DYRK2 is required for proper positioning of Rohon-Beard neurons and neural crest cells during neurulation in zebrafish. Dev Biol. 2012;370(2):223–236. doi:10.1016/j.ydbio.2012.07.032

Tendolkar A, Mokalled MH. Mechanisms underpinning spontaneous spinal cord regeneration. Development. 2025;152(20):dev204790. doi:10.1242/dev.204790

Tomé D, Almeida RD. The injured axon: intrinsic mechanisms driving axonal regeneration. Trends Neurosci. 2024;47(11):875–891. doi:10.1016/j.tins.2024.09.009

Tsarouchas TM, Wehner D, Cavone L, et al. Dynamic control of proinflammatory cytokines Il-1β and Tnf-α by macrophages in zebrafish spinal cord regeneration. Nat Commun. 2018;9(1):4670. Published 2018 Nov 7. doi:10.1038/s41467-018-07036-w

Tsata V, Wehner D. Know How to Regrow-Axon Regeneration in the Zebrafish Spinal Cord. Cells. 2021;10(6):1404. Published 2021 Jun 6. doi:10.3390/cells10061404

Wei T, Wang J, Liang R, et al. Selective inhibition reveals the regulatory function of DYRK2 in protein synthesis and calcium entry. Elife. 2022;11:e77696. doi:10.7554/eLife.77696

Westerfield M. The Zebrafish Book: A Guide for the Laboratory Use of Zebrafish (Danio rerio). 4th ed. University of Oregon Press; 2000.

Woo Y, Kim SJ, Suh BK, et al. Sequential phosphorylation of NDEL1 by the DYRK2-GSK3β complex is critical for neuronal morphogenesis. Elife. 2019;8:e50850. doi:10.7554/eLife.50850

Yang L, Miao L, Liang F, et al. The mTORC1 effectors S6K1 and 4E-BP play different roles in CNS axon regeneration. Nat Commun. 2014;5:5416. Published 2014 Nov 10. doi:10.1038/ncomms6416

Yoshida K. Role for DYRK family kinases on regulation of apoptosis. Biochem Pharmacol. 2008;76(11):1389–1394. doi:10.1016/j.bcp.2008.05.021

Yoshida S, Yoshida K. Multiple functions of DYRK2 in cancer and tissue development. FEBS Lett. 2019;593(21):2953–2965. doi:10.1002/1873-3468.13601

Zhang G, Jin LQ, Hu J, Rodemer W, Selzer ME. Antisense Morpholino Oligonucleotides Reduce Neurofilament Synthesis and Inhibit Axon Regeneration in Lamprey Reticulospinal Neurons. PLoS One. 2015;10(9):e0137670. doi:10.1371/journal.pone.0137670

Zheng B, Tuszynski MH. Regulation of axonal regeneration after mammalian spinal cord injury. Nat Rev Mol Cell Biol. 2023;24(6):396–413. doi:10.1038/s41580-022-00562-y

