## Supplementary table 1 for "The Dyrk2 kinase is required for axonal regeneration after spinal cord injury in lampreys and zebrafish"

**Supplementary table 1.** Primer sequences for in vitro transcription of sgRNAs targeting *dyrk2* and GFP (control).

| **Primer name** | **Primer type** | **Sequence (5'->3')** |
| --- | --- | --- |
| **Primers UNIVERSAL** | tracRNA + overlap secuence | AAAAGCACCGACTCGGTGCCACTTTTTCAAGTTGATAACGGACTAGCCTTATTTAACTTGCTATttctagctctaaaac |
| **sgRNA1** | T7 promotor + crRNA + overlap secuence | taatacgactcactataGGAGTTGGGGGGTCAAACAAgttttagagctagaa |
| **sgRNA2** | T7 promotor + crRNA + overlap secuence | taatacgactcactataGGGCCCTGTAAAAGCGTGATgttttagagctagaa |
| **sgRNA3** | T7 promotor + crRNA + overlap secuence | taatacgactcactataGGTGGGGGGTCAAACAACGGgttttagagctagaa |
| **GFP-sgRNA** | T7 promotor + crRNA + overlap secuence | taatacgactcactataGGCGAGGGCGATGCCACCTAgttttagagctagaa |
