## Supplementary table 2 for "The Dyrk2 kinase is required for axonal regeneration after spinal cord injury in lampreys and zebrafish"

**Supplementary table 2.** Primer sequences used for PCR amplification of the *dyrk2* locus.

| **Primer name** | **Primer type** | **Sequence (5'->3')** |
| --- | --- | --- |
| ***dyrk2*-1F** | Forward primer | TCAACTGAAAGCAAACCTAAGCC |
| ***dyrk2*-1R** | Reverse primer | TGGAAACGCTTTTCGTTACGC |
| ***dyrk2*-2F** | Forward primer | GCGCAAGTTTGCACACTCTAT |
| ***dyrk2*-2R** | Reverse primer | TCTCAGAGGGCATACCTAGCA |
| ***dyrk2*-EF** | Forward primer | AGCACCTTTGACTCCTGAGC |
| ***dyrk2*-ER** | Reverse primer | GGCTCTCTTGGATGATTCCAGT |
